# Reduced catalase activity suppresses the consequences of GSNOR deficiency in Arabidopsis and Drosophila

**DOI:** 10.64898/2026.12.27.776994

**Authors:** Yuan Li, Tao-Ho Chang, Kerstin Brzezek, Kirsti Sorhagen, Adil Hussain, Rafael Augusto Homem, Jiayue Zheng, Mark R. Miller, Colin J. Campbell, David J. Finnegan, Gary J. Loake

## Abstract

Protein *S*-nitrosylation modulates nitric oxide signalling in plants and animals. Loss of *S*-nitrosoglutathione reductase (GSNOR) causes *S*-nitrosoglutathione (GSNO) accumulation, excessive protein *S*-nitrosylation and impaired immunity. Non-enzymatic routes of GSNO removal *in vivo* remain poorly understood. A forward genetic screen in *Arabidopsis thaliana* identified two independent loss-of-function alleles of *CATALASE 3 (CAT3)* that partially restored development defects in the GSNOR-deficient mutant atgsnor1-3. Loss of CAT3 also restored resistance to *Pseudomonas syringae* and reduced protein *S*-nitrosylation in petioles. Genetic crosses and promoter-swap complementation using a CAT3 promoter fragment indicate that reduced catalase activity in plant vasculature tissue, rather than total catalase dosage, determines suppression. *In vitro*, GSNO broke down in the presence of ferrous iron and hydrogen peroxide. Adding GSNO to this reaction reduced the hydroxyl radical signal. In petiole extracts, loss of CAT3 increased the hydroxyl radical signal only when GSNOR was functional. In GSNOR-deficient *Drosophila melanogaster*, reducing catalase activity lowered protein *S*-nitrosylation and improved survival after infection with *Beauveria bassiana*. These findings support a model in which hydroxyl radicals consume excess GSNO, limiting protein *S*-nitrosylation and preserving immunity when GSNOR activity is compromised.

## Introduction

Nitric oxide (NO) is a pleiotropic gaseous signalling molecule that orchestrates a wide range of biological processes across all kingdoms of life. A major mechanism through which NO exerts its regulatory effects is *S*-nitrosylation; a reversible, redox-based post-translational modification (PTM) in which an NO moiety is covalently attached to a protein cysteine thiol to form an *S*-nitrosothiol (SNO) (Astier et al., 2011; Feng et al., 2019; Hess et al., 2005; Yu et al., 2014). By modulating target protein activity, stability or localisation, *S*-nitrosylation influences diverse cellular functions, including developmental programmes and immune responses (Astier et al., 2011; Gupta et al., 2022; Hess et al., 2005).

Cellular SNO abundance is closely linked to the level of *S*-nitrosoglutathione (GSNO), a reactive nitrogen species (RNS) and a major mobile reservoir of NO bioactivity (Airaki et al., 2011). GSNO turnover is primarily catalysed by *S*-nitrosoglutathione reductase (GSNOR), an evolutionarily conserved enzyme (Feechan et al., 2005; Liu et al., 2001; Liu et al., 2004). Genetic loss of GSNOR in both plants and animals results in systemic GSNO accumulation and increased protein *S*-nitrosylation, leading to severe developmental defects and compromised immunity to pathogens (Chen et al., 2009; Feechan et al., 2005; Lee et al., 2008; Liu et al., 2004; Que et al., 2005; Rizza et al., 2018).

Cellular SNO homeostasis is also shaped by denitrosylases that directly remove the NO group from *S*-nitrosylated proteins (Benhar et al., 2009). In mammals, thioredoxins (Trxs) and NADPH-dependent thioredoxin reductase (TrxR)-mediated denitrosylation is a key route for regulating NO signalling (Benhar et al., 2008). A similar mechanism operates in plants and in *Arabidopsis thaliana* TRXh5 selectively denitrosylates NPR1 and a subset of other *S*-nitrosylated proteins during immune response (Kneeshaw et al., 2014). Arabidopsis aldo-keto reductases also support NADPH-dependent GSNO reduction independently of GSNOR (Treffon et al., 2021). Despite these advances, the contribution of non-enzymatic GSNO-removal mechanisms *in vivo* remains poorly defined.

Cellular redox status is governed by reactive oxygen species (ROS), including hydrogen peroxide (H_2_O_2_) and the highly reactive hydroxyl radical (•OH) (Rhee, 1999). Catalases are key enzymes that protect cells from oxidative damage by detoxifying H_2_O_2_ (Chelikani et al., 2004). Loss of catalase activity markedly reduces H_2_O_2_ scavenging capacity but often produces surprisingly mild phenotypes under standard conditions as reported in mouse (Ho et al., 2004), human (Goth & Eaton, 2000) and Drosophila (Griswold et al., 1993; Orr et al., 1992), which each carry a single catalase gene. By contrast, in *Arabidopsis*, catalase activity is encoded by three genes (*CAT1, CAT2, CAT3)* (Frugoli et al., 1996) with distinct organ- and stress-responsive expression patterns and circadian regulation (Du et al., 2008; Zimmermann et al., 2006). Notably, CAT3 transcripts accumulate in inflorescence stems (bolts) and cauline leaves providing a spatially restricted context in which catalase activity could shape local redox chemistry (Zimmermann et al., 2006). Consistent with essential and partially redundant roles of catalases in plants, *Arabidopsis cat1/cat2/cat3* triple mutants show severe developmental defects and enhanced sensitivity to stress compared with wild-type plants (Su et al., 2018).

The chemical interaction between hydroxyl radical and GSNO is well characterised *In vitro (Manoj & Aravindakumar, 2000)* where •OH reacts with GSNO to yield oxidised glutathione and nitrite among other products. More broadly ROS/RNS-dependent post-translational modifications are increasingly recognised as important components of signal transduction (Moldogazieva et al., 2018) but whether direct chemical reactions between GSNO and ROS contribute meaningfully to GSNO/SNO homeostasis in living systems remains unclear.

Here we investigate a potential non-enzymatic mechanism for GSNO regulation via its interaction with ROS. Using a forward genetic screen in *Arabidopsis thaliana*, we identified independent loss-of-function alleles of CATALASE 3 (CAT3) that suppress the immune-compromised *atgsnor1-3* phenotype. Our genetic and biochemical analyses support a model in which CAT3-dependent control of H₂O₂ modulates •OH generation and, in a GSNOR-deficient context, enables GSNO to quench •OH through iron-dependent chemistry. Reducing catalase activity also suppresses the immune deficiency of *Drosophila melanogaster* with reduced GSNOR suggesting that ROS–GSNO coupling constitutes a conserved buffering mechanism linking redox homeostasis and immune function across kingdoms.

## Materials and Methods

### Plant Materials and Growth Conditions

All *Arabidopsis thaliana* plants used in this study are on a Columbia (Col-0) background unless stated otherwise. The *atgsnor1-3* knockout (*At5g43940*) (Feechan et al., 2005), *cat1* (*At1g20630*), *cat2* (*At4g35090*) and *cat3* (*At1g20620*) (Hu et al., 2010) were reported previously. Arabidopsis seeds were spread evenly in small pots, which were covered with transparent lids to maintain humidity. After 7 days, seedlings were transferred to large square pots. Plants were grown in compost containing peat moss, vermiculite and sand (4:1:1, w:w:w) at 21 °C under long-day conditions (16 h light/8 h dark), with a light intensity of 100 μmol m^-2^s^-1^ and 65% humidity. For experiments performed on growth medium, seeds were surface-sterilised before sowing, by immersion in 70% bleach (containing 4.5% (w/v) sodium hypochlorite) for 5 min, then washed sequentially with 70%, 50% and 20% (v/v) ethanol. Seeds were rinsed with sterile water, vernalised at 4 °C, plated on MS medium (4.4 g/L Murashige and Skoog salts, 1% (w/v) sucrose and 0.8% (w/v) agar), and incubated at 21 °C under long-day conditions (16 h light/8 h dark) with a light intensity of 100 μmol m^-2^s^-1^.

### EMS mutagenesis and suppressor screen

To identify genetic suppressors of the *atgsnor1-3* phenotype, approximately 35,000 *atgsnor1-3* seeds were mutagenized with ethyl methanesulfonate (EMS). Seeds were incubated in 0.3% (v/v) EMS for 12 h at room temperature with gentle rotation, then washed extensively with water. M1 seeds were sown on soil and allowed to self-fertilise. M2 progeny were screened for partial restoration of wild-type shoot morphology (recovery of apical dominance and increased inflorescence height). Two recessive suppressor lines were isolated and designated *SNOplough7* (*spl7*) and *spl8*.

### Plant genomic DNA extraction

Genomic DNA was extracted using a CTAB-based method. Briefly, rosette leaves were harvested into 1.5 mL microcentrifuge tubes and homogenised in 300 µL CTAB extraction buffer (100 mM Tris-HCl, pH 8.0; 1.4 M NaCl; 20 mM EDTA; 1% (w/v) CTAB(cetyltrimethylammonium bromide)) using a disposable micropestle. Samples were incubated at 65 °C for 10 min (or longer where required), cooled to room temperature, and extracted with an equal volume (300 µL) of chloroform. Following centrifugation at 15,000 rpm for 2 min, the aqueous phase (∼200 µL) was transferred to a fresh tube and DNA was precipitated with an equal volume of isopropanol. Samples were centrifuged at 15,000 rpm for 5 min to pellet DNA, washed once with 70% (v/v) ethanol (15,000 rpm, 2 min), air-dried, and dissolved in 100 µL nuclease-free water (overnight). DNA was stored at −20 °C.

### Genetic mapping and identification of causal mutations

The mapping population was generated by crossing *atgsnor1-3 *spl7* or *atgsnor1-3 spl8* to Ler atgsnor1-3* (introgressed line). F1 plants were self-fertilised and F2 individuals displaying the suppressor phenotype (restored apical dominance) were selected for linkage analysis.

Low resolution mapping was performed by bulked segregant analysis using pooled genomic DNA from F2 suppressor-like individuals (48 plants for *spl7* and 36 plants for *spl8*) and a set of genome-wide InDel markers (two markers per chromosome). For both *spl7* and *spl8*, the pooled F2 DNA showed linkage to marker F19G10 on the short arm of chromosome 1. Genotyping with four additional markers flanking F19G10 further confirmed linkage to this region.

High resolution mapping was performed for **spl7** only. A total of 24 markers (Table S1) spanning the linked interval were used to identify recombination breakpoints in the F2 population; individuals that were heterozygous across all markers were excluded. This analysis initially placed **spl7** between SRP54A and F19G10 (∼2.75 Mb), and subsequent genotyping narrowed the interval to ∼230 kb between T20H2-B and F2D10, within which 17 recombinants were identified among 1,101 genotyped plants. Additional markers designed within this region refined the interval to ∼60 kb between F5M15-B and F2D10-C, containing 19 annotated loci (At1g20480 – At1g20640).

Candidate genes within the ∼60 kb interval were amplified and Sanger sequenced. A G to A substitution was identified in *At1g20620* (CAT3) in **spl7** and confirmed by sequencing both strands and by comparison to Col-0 and *atgsnor1-3* controls. Because **spl7** and *spl8* were allelic, only *At1g20620* was sequenced in *spl8*, which revealed an independent C to T substitution at a different position.

### Genetic crosses

Crossing candidates were grown at 21 °C under long-day conditions (16 h light/8 h dark). At flowering, unopened *atgsnor1-3* flowers were emasculated and the unfertilised carpels were hand-pollinated with stamens from the indicated mutant lines. Seeds from cross-pollinated siliques were surface-sterilised and sown on selection MS medium containing 7.5 mg/L sulfadiazine (4-amino-N-2-pyrimidinylbenzene sulphonamide) to select the *atgsnor1-3* allele (Rosso et al., 2003). Resistant seedlings were transferred to compost and grown for 2 weeks before leaf tissue was collected for genomic DNA extraction and genotyping.

T-DNA insertion alleles (*atgsnor1-3, cat1, cat2, cat3*) were genotyped by PCR using two gene-specific primers and a T-DNA left-border primer (primer sequences in Table S1). Wild-type alleles yielded a larger amplicon, whereas T-DNA insertion alleles yielded a smaller left-border product.

PCR was performed in 25 µL reactions using GoTaq® Flexi DNA Polymerase (Promega) with 5× Green GoTaq® buffer, dNTPs (10 mM), MgCl_2_ (25 mM), primers (10 µM each), and 0.1 µL polymerase (5 U/µL). Cycling conditions were 94 °C for 1 min; 30 cycles of 94 °C for 30 s, annealing for 30 s (55 °C for *atgsnor1-3*, 70 °C for cat2, and 58 °C for other loci), and 72 °C for 1 min; followed by 72 °C for 7 min. PCR products were separated on 1% (w/v) agarose gels in TAE buffer (40 mM Tris-acetate, 1 mM EDTA) and visualised by ethidium bromide staining.

### Promoter-swap complementation and constitutive expression

For promoter-swap complementation experiment, a 1.1 kb fragment upstream of the *CAT3* start codon was amplified from Col-0 genomic DNA and cloned upstream of the *CAT2 or CAT3* coding sequence to generate promoter-swap constructs (*pCAT3::CAT2 and pCAT3::CAT3*). *CAT2* and *CAT3* coding sequences were amplified from Col-0 cDNA using Phusion® High-Fidelity DNA Polymerase (New England Biolabs) (primers listed in Table S1). Constructs were assembled in the binary vector pGreenII0229 and verified by Sanger sequencing.

For constitutive expression, the *CAT3* coding sequence was cloned into pGreenII0229-2×35S (Hellens et al., 2000) to generate 2×35S::*CAT3*. Binary vectors were introduced into *Agrobacterium* tumefaciens and transformed into *Arabidopsis* by floral dip (Clough & Bent, 1998). T1 transformants were selected by Basta (150 mg/L) spraying and advanced as required. Transgene presence was confirmed by PCR.

### Quantification of developmental phenotypes

Plant height was measured in 8-week-old plants from the shoot apex to the soil surface. For root-length assays, seeds of the same genotypes were surface-sterilised as described above, stratified at 4 °C for 48 h, and sown on ½ MS medium in Petri plates. Primary root length was recorded 10 d after germination. For hypocotyl-length assays, seedlings were grown on ½ MS medium in darkness for 10 d, and hypocotyl length was measured.

### Bacterial strains and plant inoculation

*Pseudomonas syringae* pv. tomato DC3000 (Pst DC3000) and Pst DC3000 (avrB) were revived from glycerol stocks and grown overnight at 28 °C in 5 mL LB medium (tryptone 10 g/L, yeast extract 5 g/L, NaCl 10 g/L) supplemented with rifampicin (50 µg/mL); kanamycin (50 µg/mL) was additionally included for Pst DC3000 (avrB). Cultures were pelleted (10,000 × g, 10 min, room temperature), washed 2–3 times in 0.1 M MgCl_2_, and resuspended in 0.1 M MgCl_2_. Bacterial suspensions were adjusted to the indicated OD_600_ using a spectrophotometer (GeneQuant 1300).

Four-week-old plants were syringe-infiltrated (1 mL syringe without needle) on the abaxial side of half a leaf with Pst DC3000 at OD_600_ = 0.002 (disease resistance assays) or OD_600_ = 0.02 (defence gene expression assays), and with Pst DC3000 (avrB) at OD_600_ = 0.02 (cell death assays).

### Disease resistance assays

Pst DC3000 was inoculated as described above. Leaf tissue was harvested at 0 and 5 days post-inoculation (dpi). Inoculated leaf discs (∼0.5 cm^2^) were homogenised in 200 µL 0.1 M MgCl_2_, serially diluted in 0.1 M MgCl_2_, and plated on LB agar (1% (w/v) agar) containing rifampicin (50 µg/mL). Colony-forming units (CFU) were counted after 2 d incubation at 28 °C and expressed as CFU/cm^2^.

### Cell death assays

Cell death assays were modified from a previous study (Yun et al., 2011). Four-week-old plants were syringe-infiltrated (half a leaf) with Pst DC3000 (avrB) (OD_600_ = 0.02). Cell death was visualised by trypan blue staining. At 24 h post-inoculation, leaves were immersed in 5 mL trypan blue staining solution (0.01 g trypan blue dissolved in 10 mL H_2_O, 10 mL 80% (w/w) lactic acid, 10 mL phenol and 10 mL glycerol) and boiled for 5 min. Leaves were destained in 2.5% (w/v) chloral hydrate for ≥2 d (until background was cleared), mounted, scanned, and quantified.

Staining intensity was quantified in Fiji (Schindelin et al., 2012) by measuring mean grey value of the inoculated region and subtracting the mean grey value of an uninoculated region from the same leaf.

### Protein Extraction from *Arabidopsis*

Plant tissues (e.g., petioles, leaves) were harvested, flash-frozen in liquid nitrogen, and ground to a fine powder. Total protein was extracted by homogenising the powder in HEN buffer (100 mM HEPES, pH 7.8, 1 mM EDTA, 0.1 mM neocuproine) supplemented with a protease inhibitor cocktail (Sigma-Aldrich). The homogenate was centrifuged at 13,000 rpm for 15 min at 4 °C, and the supernatant containing the total protein was transferred to a fresh pre-chilled tube. Protein concentration was determined using the Bradford assay (Bradford, 1976).

### Biotin-Switch Assay

The biotin-switch technique was used to detect *S*-nitrosylated proteins (Jaffrey & Snyder, 2001). Total protein extracts from plant or fly tissues were prepared as described in other paragraphs. For thiol blocking, 50 µg total protein was incubated in blocking buffer (250 mM HEPES, pH 7.7, 1 mM EDTA, 0.1 mM neocuproine, 5% (w/v) SDS, 0.4 M N-ethylmaleimide (NEM)) at 55 °C for 20 min with intermittent mixing (every 5 min). Proteins were precipitated by adding 2 volumes of ice-cold acetone, pelleted by centrifugation, washed once with 75% (v/v) acetone, and air-dried. Pellets were dissolved in HEN buffer containing 1% (w/v) SDS. Samples were split into two aliquots and labelled with biotin-HPDP (4 mM; N-[6-(biotinamido)hexyl]-3’-(2’-pyridyldithio)propionamide) in the presence of either sodium ascorbate (0.5 mM; reduction step) or sodium chloride (0.5 mM; negative control) in a final volume of 500 µL. Reactions were incubated at room temperature for 1 h, and proteins were re-precipitated with an equal volume of ice-cold acetone. Pellets were air-dried, resuspended in 10 µL of 1% (w/v) SDS, separated by SDS–PAGE and analysed by immunoblotting using HRP-conjugated anti-biotin antibody.

### SDS-Polyacrylamide Gel Electrophoresis (SDS-PAGE), Coomassie staining and immunoblotting

Protein samples were mixed with loading buffer to a final composition of 50 mM Tris-HCl (pH 6.8), 2% (w/v) SDS, 10% (v/v) glycerol and 0.02% (w/v) bromophenol blue, heated where appropriate, and resolved by SDS–PAGE.

Where self-cast gels were used, a 4% (w/v) stacking gel (final: 0.125 M Tris-HCl, pH 6.8, 0.1% (w/v) SDS, acrylamide/bis-acrylamide (30%/0.8%), 0.05% (w/v) APS and 0.1% (v/v) TEMED) was poured above a 10% (w/v) resolving gel (final: 0.375 M Tris-HCl, pH 8.8, 0.1% (w/v) SDS, acrylamide/bis-acrylamide (30%/0.8%), 0.05% (w/v) APS and 0.1% (v/v) TEMED). Gels were run at 70 V through the stacking gel and then at 140 V until the dye front reached the bottom.

For Coomassie staining, gels were incubated in staining solution (0.25% (w/v) Brilliant Blue R, 40% (v/v) methanol, 7% (v/v) acetic acid) for 30 min and destained overnight in 40% (v/v) methanol and 10% (v/v) acetic acid.

For immunoblotting, proteins were transferred to nitrocellulose membranes overnight at 20 V at 4 °C. Membranes were washed briefly in PBS containing 0.1% (v/v) Tween-20 (PBS–T) and blocked in 2% (w/v) BSA in PBS–T for 1 h at room temperature. Membranes were incubated with HRP-conjugated anti-biotin antibody in PBS–T for 1 h at room temperature, washed four times in PBS–T, and developed using SuperSignal™ West Pico/Dura chemiluminescent substrate (Thermo Scientific). Chemiluminescent signals were captured on X-ray film or a digital imager.

### Catalase activity assay

Catalase activity was measured as described previously (Contento & Bassham, 2010) with minor adapatations. For each sample, 200 mg leaf tissue were collected from four to six different plants of the same age and ground in chilled extraction buffer (100 mM potassium phosphate buffer, pH 6.5; cOmplete, EDTA-free protease inhibitor (Roche)). The samples were centrifuged at 10,000 × g for 15 min at 4 °C (IEC MicroMax Microcentrifuge, placed in a cold room). A 25 µL sample of the supernatant was added to 975 µL of 100 mM potassium phosphate buffer (pH 6.5) containing 5 mM H₂O₂ and the change in A₂₄₀ was measured for 3 min. The rate of decomposition of H₂O₂ by catalase was calculated using a micromolar extinction coefficient of 0.0436 cm²/µmol.

### Hydrogen peroxide quantification

Hydrogen peroxide was quantified in *Arabidopsis* using a potassium iodide (KI) assay (Francesco Loreto & Violeta Velikova, 2001). Briefly, 4-week-old plants were weighed and homogenised in 0.1% (w/v) trichloroacetic acid (TCA; Sigma). Homogenates were centrifuged at 10,000 × g for 20 min at 4 °C and the supernatant was retained. Plant extracts (250 µL) were mixed with 250 µL of 10 mM phosphate buffer (pH 7.0) and 500 µL of 1 M KI. Absorbance was measured at 390 nm using a spectrophotometer. H_2_O_2_ concentration was calculated from a standard curve prepared with known concentrations of H_2_O_2_ (Sigma) and normalised to fresh weight.

### Determination of degradation of GSNO by hydroxyl radical *In vitro*

GSNO was synthesized chemically (Hart, 1985). 50 mL of reduced glutathione (625 mM, dissolved in 625 mM HCl) was mixed thoroughly with an equal molar amount of NaNO₂ (final concentration of 625 mM) for 10 min at 4 °C. After the reaction, a 2.5-volume (125 mL) quantity of acetone were added to the mixture to crystallise the GSNO with constant stirring for more than 40 min at 4 °C. The synthesised GSNO (fine pale pink powder) was filtered off. The remaining GSNO powder was washed with ice-cold water five times, followed by acetone for three times and finally, diethyl ether 3 times at 4 ℃. The GSNO powder was air-dried in the dark in a laminar flow cabinet. GSNO has a characteristic S-glutathiol absorption peak in the UV region at 335 nm in aqueous solutions and its molar extinction coefficient is 922 M⁻¹cm⁻¹ (Broniowska et al., 2013). Therefore, the purity of self-made GSNO can be examined with simple photometric techniques, being around 70% (w/w).

Determination of the degradation of GSNO by hydroxyl radicals was performed by mixing pure chemicals *In vitro*. Synthesised GSNO, H₂O₂ and FeSO₄ were used to examine these chemicals’ interactions. The spectrophotometer’s absorbance range (GeneQuant 1300, Cambridge, UK) is up to 2.5 A, which is equivalent to 2.75 mM GSNO. Therefore, the concentration of GSNO at the start of chemical interaction was set to around 2.65 mM. H₂O₂ provided a source for hydroxyl radicals and the FeSO₄ triggered the Fenton reaction to produce these molecules. The pure chemicals (H₂O₂, FeSO₄ and GSNO) were mixed with different combinations. After mixing the three chemicals in different combinations, the GSNO concentrations were examined by the spectrophotometer (OD₃₃₅). The mixtures were incubated on ice and in the dark, and the GSNO concentrations were analysed by spectrophotometer (OD₃₃₅) hourly after incubation.

### Measuring hydroxyl radical via electron paramagnetic resonance (EPR)

Hydroxyl radical production was assessed by spin-trap electron paramagnetic resonance (EPR), modified according to a previous publication (Renew et al., 2005). *Arabidopsis seedlings* were grown on MS agar and 1-week-old tissue was harvested for analysis. Approximately 50 mg of seedlings was homogenised in 200 µL of 20 mM phosphate buffer (pH 7.0) containing 50 mM 4-POBN (4-pyridyl 1-oxide N-tert-butylnitrone) and 10% (v/v) ethanol. Homogenates were sonicated for 10 min and incubated at room temperature for 50 min.

Following incubation, samples were centrifuged at 10,000 × g for 5 min to remove debris. Supernatant (50 µL) was loaded into a capillary tube (Brand®; VWR) and sealed with Cristaseal (VWR). EPR spectra were acquired at room temperature using an X-band spectrometer (Magnettech MS-200; Berlin, Germany) with the following settings: microwave frequency 9.717 GHz, modulation frequency 100 kHz, modulation amplitude 2 G, and microwave power 63 mW (Renew et al., 2005). Signal intensity was quantified on an arbitrary scale as the area under the spectrum using MultiPlot.

### *Drosophila* Stocks and Maintenance

*Drosophila melanogaster* lines were maintained at 22 °C on yeast cornmeal agar medium (YCMA) (1 L H_2_O, glucose 78.5 g, maize meal 71.5 g, Yeast 50 g, agar 10.7 g, Nipagen 2.7 g, propionic acid 3.25 mL). The Drosophila strains used in these experiments are listed in Table S3. *cat*^n4^, *fdh*^cp3^/*cat*^+^ flies were generated by crossing strains #905 and #973 and selecting Sb^+^ and Ser^+^ progeny for infection. The genotype of these was confirmed by PCR and sequencing.

### Total Protein Extraction from Drosophila

Flies were flash-frozen in liquid nitrogen and homogenised in extraction buffer (50 mM Tris-HCl, pH 7.5, 150 mM NaCl, 5 mM EDTA, 0.1% (v/v) Triton X-100) at a ratio of 20 µL per fly. The buffer was freshly supplemented with protease inhibitors (50 μg/mL TPCK, 50 μg/mL TLCK, and 0.5 mM PMSF). Samples were centrifuged at 13,000 rpm at 4 °C for 15 min, and the supernatant was transferred to a fresh pre-chilled tube. Protein concentration was measured using the Bradford Assay (Bradford, 1976).

### GSNOR activity assay

GSNOR activity was measured spectrophotometrically at 340 nm using a modified method based on a published protocol (Sakamoto et al., 2002). Drosophila total protein extracts were desalted using protein desalting spin columns (Thermo Fisher Scientific, Rockford, IL, USA). Protein concentrations were determined and 30 μL of desalted protein samples containing about 70 - 120 μg of protein were added to 300 μL of assay mix (20 mM Tris-HCl (pH 8), 0.2 mM NADH, and 0.5 mM EDTA). The NADH decomposition without GSNO was observed for 75 s. The enzymatic reaction was started by adding 10 μL of a GSNO solution into the assay mix to achieve a final GSNO concentration of 400 μM. The decrease in NADH was measured at A_340_.

### *Drosophila* genomic DNA extraction

Thirty flies were frozen at -70 °C and then homogenised with a disposable plastic grinder in 400 μL of 100 mM Tris-HCl, pH 7.5, 100 mM EDTA, 100 mM NaCl, 0.5% SDS (Sodium Dodecyl Sulphate). The homogenate was incubated at 65 °C for 30 min and then 800 μL of 1.67 M C_2_H_3_O_2_K and 4 M LiCl were added to the tubes, followed by incubation on ice for 10 min and a subsequent centrifugation at 14,000 rpm for 15 min. Equal volumes of the supernatant were transferred to two clean tubes, and DNA was precipitated by adding 700 μL isopropanol followed by centrifugation at 14,000 rpm for 15 min. The pellet was then dissolved in 100 μL sterile distilled water.

### Total RNA extraction from *Drosophila*

Five adult female flies were frozen in liquid nitrogen and then homogenised in 500 μL of TRIzol (Invitrogen) using a disposable plastic grinder. The homogenate was left at room temperature for 5 min followed by centrifugation at 12,000 rpm for 10 min at 4 °C. 180 μL of the supernatant were transferred to a new microcentrifuge tube and 60 μL of chloroform was added. The homogenate and chloroform were mixed vigorously by hand followed by incubation at room temperature for 3 min and centrifugation at 10,000 rpm for 15 min at 4 °C. About 80 μL of the upper phase was transferred to a new microcentrifuge tube and 100 μL of isopropanol was added followed by incubation at room temperature for 5 min and centrifugation at 12,000 rpm for 10 min at 4 °C. The supernatant was replaced by 600 μL of 75% (v/v) ethanol followed by centrifugation at 2,200 × g for 5 min at 4 °C. After removing the supernatant, the RNA pellet was dried in a laminar flow cabinet and then dissolved in 55 μL of diethylpyrocarbonate (DEPC) treated water.

### Quantitative RT-PCR

Expression of the antimicrobial peptide-encoding gene *Drosomycin* (*Drs*) was quantified by reverse transcript quantitative PCR (RT-qPCR) using SYBR Green I Master Mix (Thermo Fisher Scientific) in a LightCycler 480 system (Roche). Relative gene expression levels were quantified using the 2^-ΔΔCt^ method (Livak & Schmittgen, 2001), with the housekeeping gene *Rp49* (ribosomal protein 49) serving as an internal control for normalisation. The primers and conditions used to quantify the expression of *Drs* have been described previously (Romeo & Lemaitre, 2008).

### Assaying sensitivity to infection with *B. bassiana*

*Beauveria bassiana* was grown at 29 °C on potato dextrose agar (39 g PDA (Sigma P2182) in 1 L of water) supplemented with 50 μg/mL chloramphenicol. Once the mycelium had completely covered the plate, sporulation was induced by protecting the plates from light and allowing the plates to dry in a fume hood until completely desiccated. Dried plates were stored in the dark at 4 °C until use. For infection assays, groups of twenty flies aged 3 to 7-day-old flies were anaesthetised on ice and transferred to a 2 mL microcentrifuge tube containing *B. bassiana* mycelium and spores scraped from an area of about 1 cm^2^ of a dried culture plate. The tubes were then shaken gently by hand for 2 min to coat the flies with fungal material, after which the flies were transferred to vials containing YCMA medium, maintained at 29 °C, and the number of surviving flies was recorded over time. Flies that died within 2 h of inoculation were excluded from the analysis. Survival assays were performed using three independent vials per genotype (20 flies per vial).

## Results

### CAT3 loss-of-function alleles suppress the *atgsnor1-3* phenotype

To identify factors that modulate excessive *S*-nitrosylation we performed a forward genetic screen for suppressors of the *atgsnor1-3* mutant phenotype. Ethyl methanesulfonate (EMS)-mutagenized *atgsnor1-3* seeds were screened in the M2 generation for recovery of wild-type shoot morphology (Fig. 1A). We isolated two recessive suppressor lines designated *SNOplough7* (**spl7**) and *spl8*, which partially restored apical dominance. Both *atgsnor1-3 spl7* and *atgsnor1-3 spl8* plants reached approximately two-thirds of the height of wild-type Col-0 plants (Fig. 1A and C). By contrast root length remained significantly shorter than that of Col-0 and was statistically indistinguishable from the parental *atgsnor1-3* line (Fig. 1B, D). Fertility was also not fully restored as siliques of both suppressors contained only half to two-thirds of the seed number of Col-0, and were not significantly different from the *atgsnor1-3* parent (Fig. S1A). Likewise, germination frequency was approximately 85% for both suppressors and *atgsnor1-3*, compared with nearly 100% for Col-0 (Fig. S1B).

**Figure 1.**
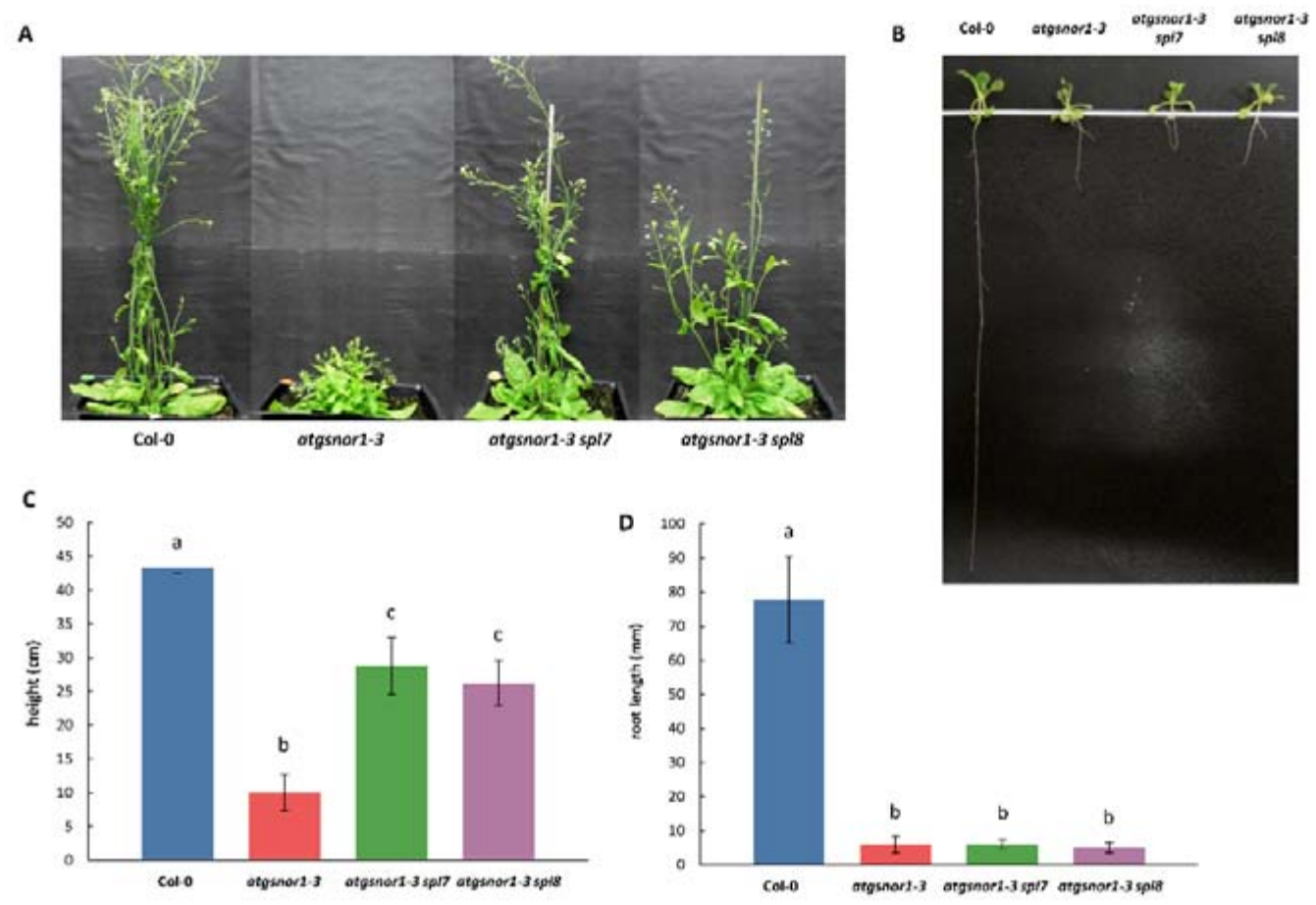
CAT3 loss-of-function alleles partially suppress the *atgsnor1-3* shoot phenotype. (A) Representative morphology of 8-week-old soil-grown *Arabidopsis* thaliana plants (left to right): Col-0, atgsnor1-3, *atgsnor1-3 spl7* and *atgsnor1-3 spl8*. (B) Representative morphology of *Arabidopsis* thaliana plant roots (left to right): Col-0, *atgsnor1-3*, *atgsnor1-3 spl7* and *atgsnor1-3 spl8*. (C) Shoot height (cm) of 7-week-old plants of the indicated genotypes. Data are means ± SD (Col-0, n = 6 biological replicates; other genotypes, n = 5 biological replicates per experiment); the experiments were repeated three times with similar results. (D) Primary root length (mm) of 2-week-old seedlings of the indicated genotypes. Data are means ± SD (n = 6 biological replicates per genotype per experiment); experiments were repeated three times with similar results. Different letters indicate statistically significant differences among genotypes (Duncan’s multiple range test, P < 0.01); groups sharing at least one letter are not significantly different

To identify the causal mutation(s), we generated a mapping population by crossing *atgsnor1-3 *spl7* and *atgsnor1-3 spl8** to a Ler *atgsnor1-3* introgressed line. F1 plants were self-fertilised and F2 individuals with restored apical dominance were selected for mapping. Bulk segregant analysis indicated linkage of both suppressor mutations to the short arm of chromosome 1 and subsequent high-resolution mapping for *spl7* using 24 markers localised the mutation between markers SRP54A and F19G10, and further narrowed the interval to a 60 kb region between markers F5M15-B and F2D10-C encompassing 19 annotated loci (Fig. S2), Sequencing of this interval identified a G-to-A point mutation in *At1g20620* in *spl7* and an independent C-to-T mutation in *spl8* (Fig.S3A). *At1g20620* encodes CATALASE 3 (CAT3), (Frugoli et al., 1996; Michael & McClung, 2002). The *spl7* mutation predicts an arginine-to-lysine substitution at position 56, whereas *spl8* predicts an arginine-to-cysteine change at position 120 (Fig. S3B). Notably, mutations in CAT3 were also recovered in another independent EMS screen that restored *atgsnor1-3* (Chen et al., 2020), supporting CAT3 as a recurrent suppressor locus of *atgsnor1-3* phenotype.

### Suppression of the *atgsnor1-3* phenotype requires loss of CAT3 function and is determined by the CAT3 expression domain

To assess the functional impact of *spl7* and *spl8* mutations, we examined conservation of the affected residues. Alignment of the three *Arabidopsis catalases*, and comparison with catalase from maize, mouse and human, showed that both substitutions occur within highly conserved regions (Fig. S4A, B). Consistent with impaired CAT3 function, total leaf catalase activity in leaf extracts was reduced by approximately 50% in *atgsnor1-3 spl7*, *atgsnor1-3 spl8* and the T-DNA knockout atcat3 (hereafter *cat3*), whereas Col-0 and *atgsnor1-3* showed comparable catalase activity (Fig. S5A).

To test whether phenotypic suppression reflects a general reduction in catalase activity or a specific requirement for *CAT3*, we generated double mutants with *atgsnor1-3* and *cat1*, *cat2* or *cat3*, as well as an *atgsnor1-3, *cat2*, cat3* triple mutant. Only genotypes lacking functional CAT3 (*atgsnor1-3 cat3* and *atgsnor1-3 cat2 cat3*) restored apical dominance and increased shoot length, whereas loss of *CAT1* or *CAT2* did not (Fig. 2A, S7A). These data indicate that suppression of the *atgsnor1-3* phenotype depends specifically on the loss of *CAT3* function, rather than a non-specific decrease in total catalase activity.

**Figure 2.**
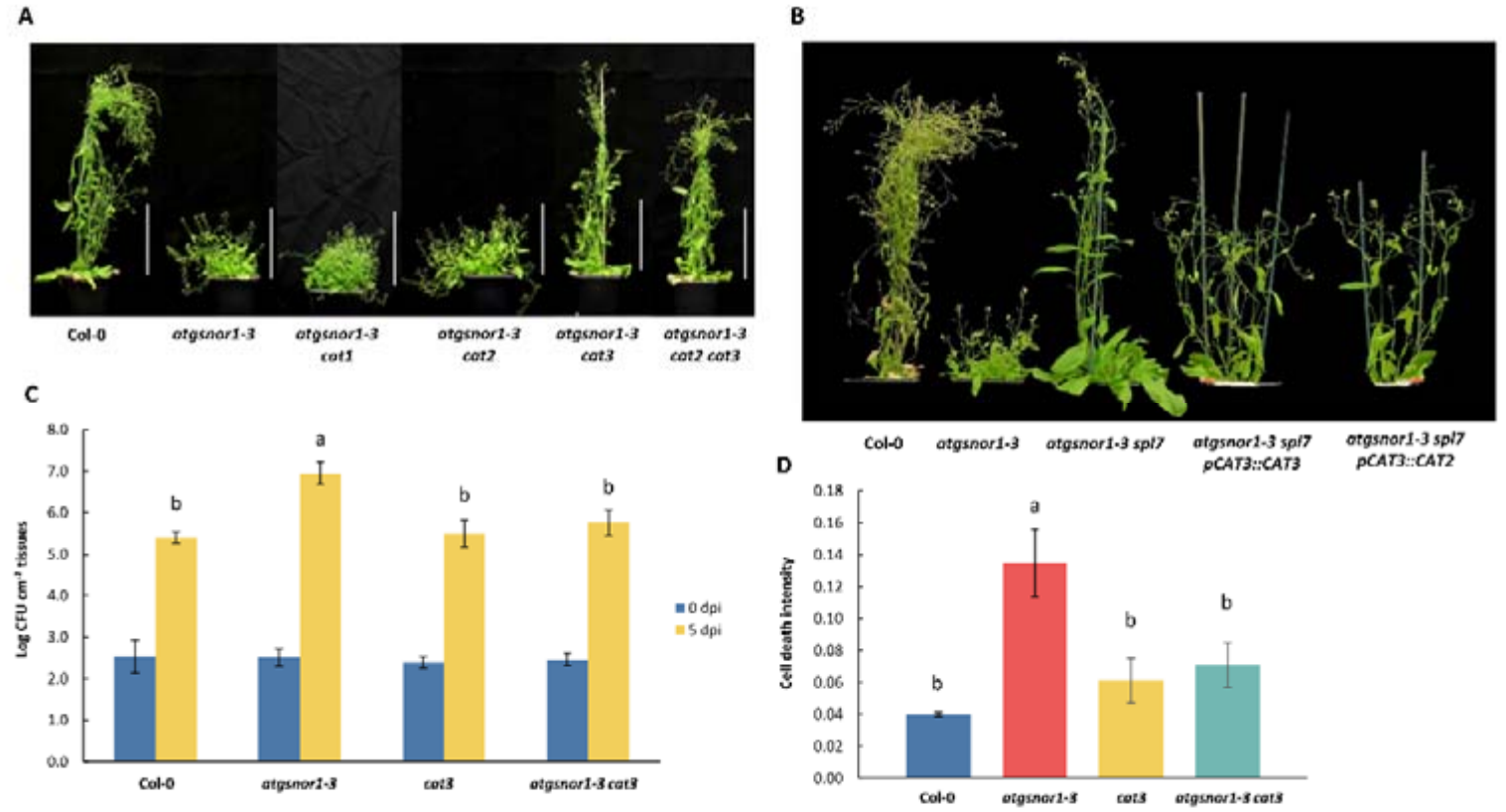
Suppression of *atgsnor1-3* requires loss of CAT3 function and is determined by the CAT3 expression domain. (A) Representative morphology of 8-week-old soil-grown Col-0, *atgsnor1-3* and the indicated catalase mutant combinations in the *atgsnor1-3* background. (B) Promoter-defined complementation of the suppressor phenotype. Representative morphology of Col-0, *atgsnor1-3*, *atgsnor1-3 spl7*, and *atgsnor1-3 spl7* lines expressing CAT3 or *CAT2* driven by the 1.1 kb CAT3 promoter (pCAT3::CAT3 and pCAT3::CAT2). (C) Disease resistance of Col-0, *atgsnor1-3*, *cat3* and *atgsnor1-3 cat3* plants challenged with *Pseudomonas syringae* pv. *tomato* (Pst) DC3000. Bacterial titres (log CFU cm−2 tissue) were quantified at 0 and 5 d post-inoculation. Data are means ± SD (n = 6 biological replicates per genotype per experiment); experiments were repeated three times with similar results) from three independent experiments. (D) HR-associated cell death of Col-0, *atgsnor1-3*, *cat3* and *atgsnor1-3 cat3* plants challenged with avirulent Pst DC3000 (avrB). Cell death intensity was quantified 24 h after inoculation as the difference in mean grey value between inoculated and uninoculated areas. Data are means ± SD (n = 4 biological replicates per genotype per experiment); experiments were repeated three times with similar results. Different letters indicate statistically significant differences among genotypes (one-way ANOVA with LSD post hoc test, P < 0.05).

We next performed complementation analysis to confirm CAT3 as the causal locus and to probe whether its spatial expression contributes to *atgsnor1-3* suppression. Constitutive expression of CAT3 driven by the CaMV *2x35S* promoter did not fully revert the suppressor phenotype (Fig. S5B), consistent with the known tissue- and circadian-regulated expression of *Arabidopsis* catalase genes (Du et al., 2008; Michael & McClung, 2002). We therefore tested whether catalase activity driven by a 1.1 kb *cat3* promoter fragment reported to be vasculature-enriched (Zimmermann et al., 2006) is sufficient to restore the *atgsnor1-3* mutant phenotype. Introducing either CAT3 or CAT2 under 1.1 kb *cat3* promoter (*pCAT3::CAT3 and pCAT3::CAT2*) into *atgsnor1-3 spl7* plants reverted restored apical dominance and partially shifted multiple developmental traits towards the parental *atgsnor1-3* state (Fig. 2B; Fig. S6). Together, these results support the conclusion that catalase activity in the vascular tissue, rather than catalase isoform identity or total catalase dosage, determines the suppression of the *atgsnor1-3* phenotype.

Having established the genetic basis of suppression, we addressed whether loss of CAT3 also restores immune competence in the *atgsnor1-3* background. Following inoculation with virulent *Pseudomonas syringae* pv. *tomato* (*Pst*) DC3000, bacterial growth was elevated in *atgsnor1-3* plants relative to Col-0, whereas proliferation in *atgsnor1-3 cat3* was reduced to levels similar to wild-type (Fig. 2C). When challenged with avirulent Pst DC3000 (avrB), *atgsnor1-3* plants displayed enhanced hypersensitive response (HR)-associated cell death, whereas HR in *atgsnor1-3 cat3* was attenuated to a level comparable with Col-0 (Fig. 2D). Finally, biotin-switch assays showed that the elevated *S*-nitrosylation observed in *atgsnor1-3* petiole extract was reduced in *atgsnor1-3 cat3* (Fig. 3A), indicating that *CAT3* loss suppresses both immune defects and hyper-*S*-nitrosylation associated with GSNOR deficiency.

**Figure 3.**
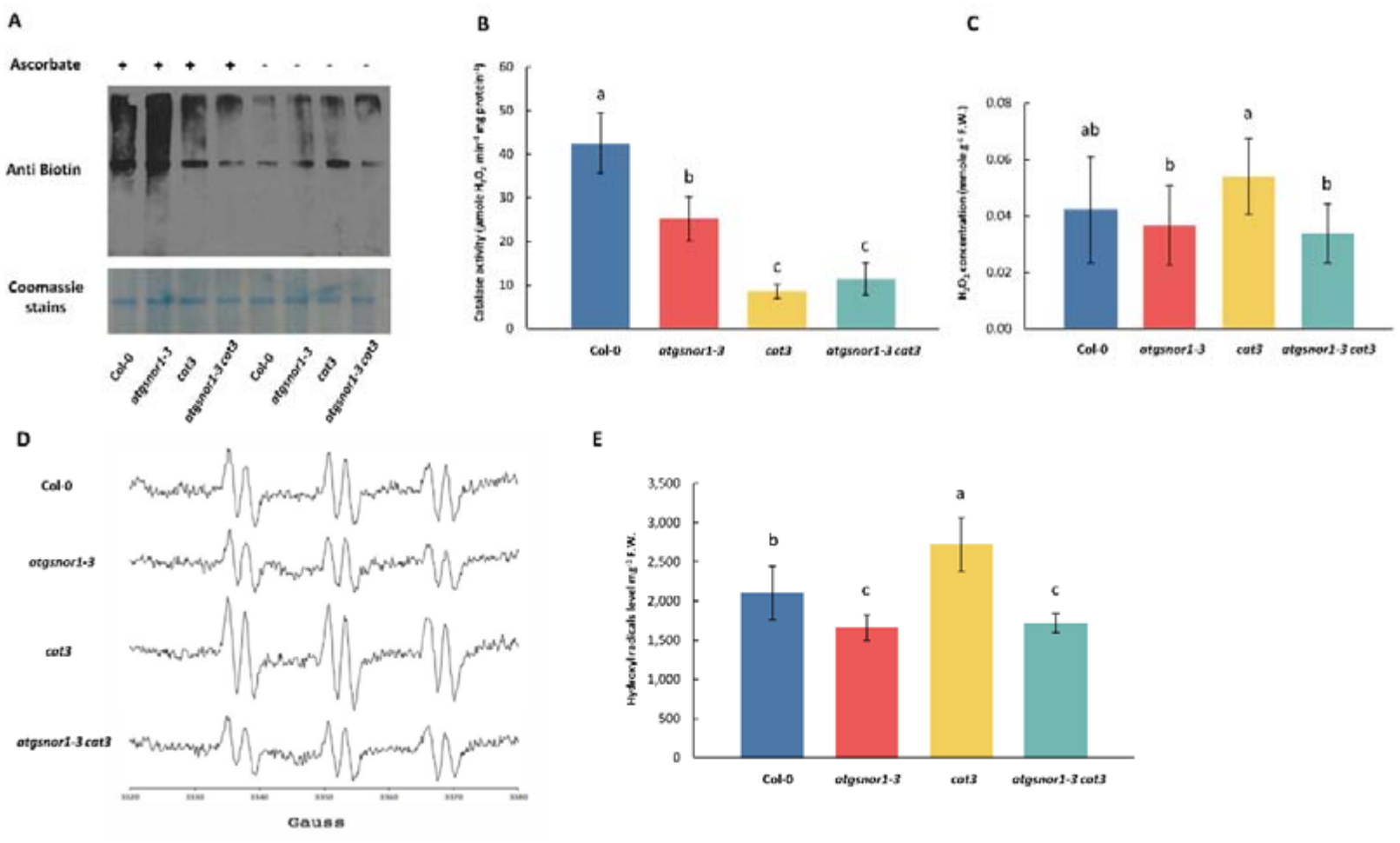
CAT3 loss reduces petiole *S*-nitrosylation and modulates ROS chemistry in a GSNOR-deficient background. (A) Biotin-switch assay of *S*-nitrosylated proteins from petiole extracts of 4-week-old Col-0, *atgsnor1-3*, *cat3* and *atgsnor1-3 cat3*. Ascorbate-dependent labelling (+asc) was compared with the no-ascorbate control (−asc). Biotinylated proteins were detected by immunoblotting with anti-biotin; Coomassie staining is shown as a loading control. (B) Catalase activity in petiole extracts from 1-week-old seedlings of the indicated genotypes. Data are means ± SD (n = 4) from three independent experiments. (C) Hydrogen peroxide (H_2_O_2_) concentration in petiole extracts from 1-week-old seedlings of the indicated genotypes, quantified using the potassium iodide (KI) method. Data are means ± SD (n = 4 biological replicates per genotype per experiment); experiments were repeated three times with similar results. (D) Representative EPR spectra of the spin-trap (4-POBN; α-(4-pyridyl-1-oxide)-N-tert-butylnitrone) adduct after incubation with 1-week-old seedling extracts of the indicated genotypes. (E) Quantification of •OH levels derived from EPR spin-trap signal intensities. Data are means ± SD (n = 12 biological replicates per genotype per experiment); experiments were repeated three times with similar results. Different letters indicate statistically significant differences among genotypes (one-way ANOVA with LSD post hoc test, P < 0.05).

### CAT3 loss alters •OH signatures in a GSNO-dependent manner

To probe how CAT3 loss suppresses hyper-*S*-nitrosylation in *atgsnor1-3*, we measured catalase activity and hydrogen peroxide (H_2_O_2_) levels in the petiole tissue, where CAT3 is preferentially expressed (Zimmermann et al., 2006). Catalase activities were reduced in *cat3* and *atgsnor1-3 cat3* relative to Col-0 (Fig. 3B). Hydrogen peroxide levels, quantified using a potassium iodide assay (F. Loreto & V. Velikova, 2001), were elevated in *cat3* relative to the other genotypes, whereas *atgsnor1-3* and *atgsnor1-3 cat3* showed comparable H_2_O_2_ levels (Fig. 3C). We next quantified hydroxyl radicals (•OH) in plant petiole tissue by electron paramagnetic resonance (EPR) with the hydroxyl-sensitive spin-trap POBN (Steffen-Heins & Steffens, 2015). The •OH signal was increased in *cat3* compared with Col-0, *atgsnor1-3* and *atgsnor1-3 cat3* (Fig. 3D, E). Thus, although CAT3 loss promotes •OH accumulation in a wild-type background, *atgsnor1-3 cat3* does not display elevated •OH, suggesting that GSNOR deficiency alters ROS chemistry downstream of H_2_O_2_.

To explain why •OH fails to accumulate in *atgsnor1-3 cat3* petiole despite reduced catalase activity, we tested whether GSNO can directly quench H₂O₂ derived •OH by reconstituting an Fe^2+^/H_2_O_2_ Fenton reaction *In vitro* (Fenton, 1894; Fry, 1998; Manoj & Aravindakumar, 2000; Schopfer, 2001). Spectrophotometric monitoring revealed GSNO degradation following co-incubation with H₂O₂ and FeSO₄ (Fig. S8A). Conversely, addition of GSNO reduced the spin-trap EPR signal corresponding to •OH in the same reaction mixture (Fig. S8B). Together, these *In vitro* data suggest an iron-dependent reaction in which GSNO and H₂O₂-derived •OH mutually quench each other.

### Reduced catalase activity restores immunity and reduces nitrosative stress in GSNOR-deficient *D. melanogaster*

To test whether the GSNO-ROS relationship observed in plants is conserved in animals, we used *D. melanogaster*, which encodes a single catalase. The *Drosophila* catalase protein shares high amino-acid sequence similarity with *Arabidopsis* CAT3 (Fig. S9A). We crossed a CRISPR knockout line lacking GSNOR function (*fdh*^*cp3*^/*fdh*^*cp3*-^) with the heterozygous catalase mutant *cat^n4^* (Griswold et al., 1993; Orr et al., 1992). Because the cat^n4^ allele is recessive lethal in homozygotes (*cat^n4^/cat^n4^*), it was maintained and analysed as a heterozygote *(cat^n4^/cat^+^).* We generated *cat^+^, *fdh*^*cp3*^/cat^n4^, *fdh*^*cp3*^* progeny and verified their genotypes by Sanger sequencing (Fig. S9B). Enzyme assay confirmed complete loss of GSNOR activity in both **fdh*^*cp3*^/*fdh*^*cp3*^ and cat^+^, *fdh*^*cp3*^/cat^n4^, *fdh*^*cp3*^* flies (Fig. S9C), whereascat^+^, **fdh*^*cp3*^/cat^n4^, *fdh*^*cp3*^* flies exhibited an approximately 50% reduction in catalase activity relative to wild-type (Oregon-R) flies (Fig. S9D).

We next tested whether reducing catalase activity rescues the immune deficiency associated with GSNOR loss(Homem et al., 2027). Upon challenge with the entomopathogenic fungus Beauveria bassiana (Roxström-Lindquist et al., 2004), *fdh*^*cp3*^/*fdh*^*cp3*^ flies showed markedly reduced survival post-inoculation compared with Oregon-R flies, whereas *cat^+^, *fdh*^*cp3*^/cat^n4^, *fdh*^*cp3*^* flies exhibited survival comparable to Oregon-R (Fig. 4A). Consistent with restored antifungal immunity, qPCR analysis showed that induction of the gene Drs, encoding the antifungal peptide Drosomycin (Fehlbaum et al., 1994), was restored *in cat^+^, *fdh*^*cp3*^/cat^n4^, *fdh*^*cp3*^* flies (Fig. 4B). This reversed the reduction in Drs induction observed in GSNOR-deficient flies.

**Figure 4.**
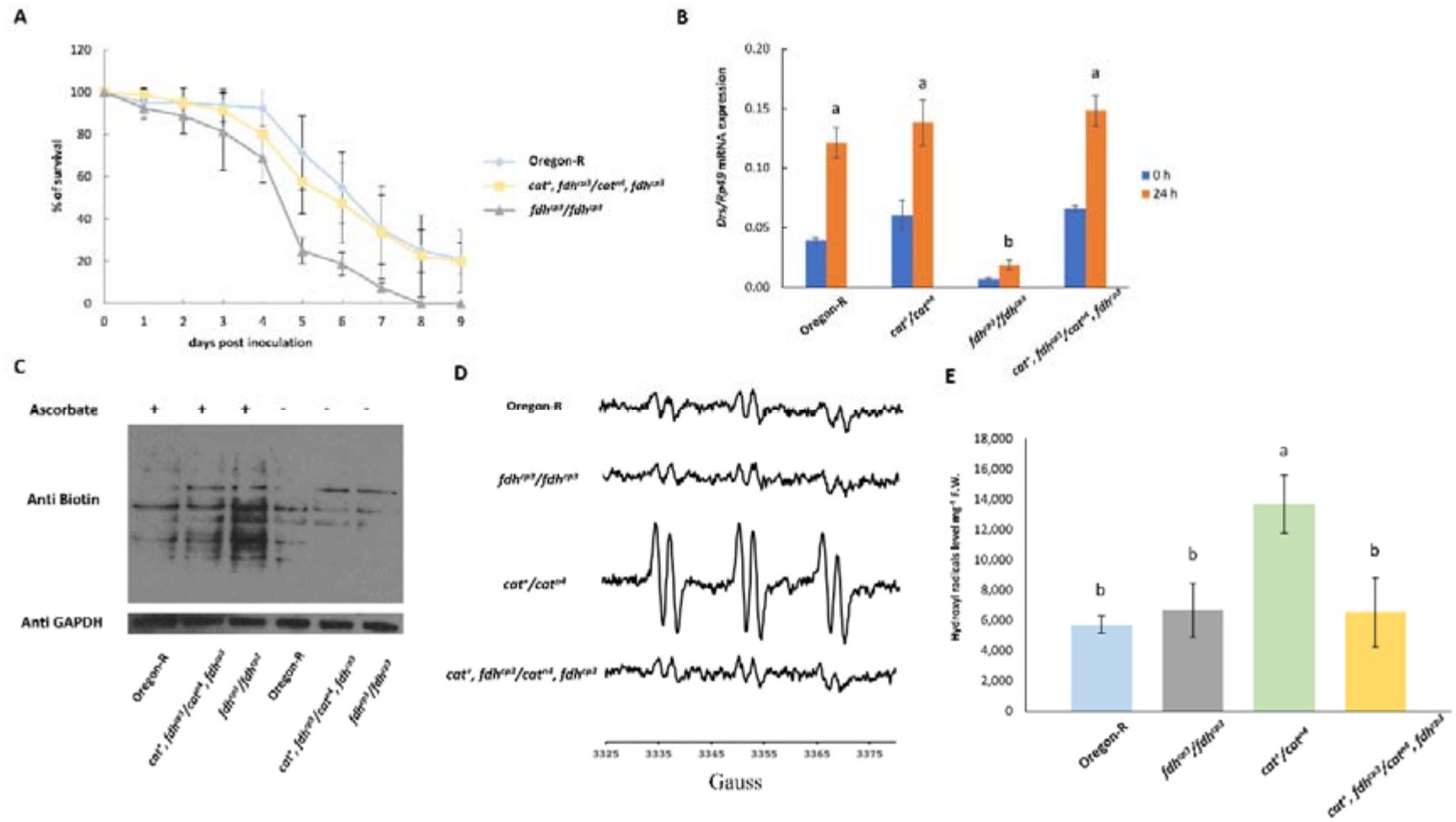
Reduced catalase activity restores antifungal immunity and partially normalises nitrosative and oxidative stress in GSNOR-deficient *Drosophila.* (A) Survival of adult flies following infection with Beauveria bassiana. Survival was monitored for Oregon-R; cat^n4^, *fdh*^*cp3*^/*fdh*^*cp3*^, *cat^+^; cat^+^/cat^n4^* and *fdh*^*cp3*^/*fdh*^*cp3*^ flies. Data are means ± SD (n = 20 flies per vial, 3 individual vials per genotype per experiment); experiments were repeated three times with similar results. (B) Relative *Drs* abundance before infection (0 h) and 24 h after *B. bassiana* infection, determined by RT-qPCR and normalised to *Rp49*. Data are means ± SD; experiments were repeated three times with similar results. Different letters indicate statistically significant differences among groups (two-way ANOVA with Tukey’s multiple comparisons test, P < 0.01). (C) Biotin-switch assay of *S*-nitrosylated proteins from whole-fly extracts. Ascorbate-dependent labelling (+) was compared with the no-ascorbate control (−). Biotinylated proteins were detected with anti-biotin; anti-GAPDH is shown as a loading control. (D) Representative EPR spectra of the spin-trap (4-POBN; α-(4-pyridyl-1-oxide)-N-tert-butylnitrone) adduct after incubation with homogenised fly extracts of the indicated genotypes. (E) Quantification of hydroxyl radical (•OH) levels by EPR spin trapping. Data are means ± SD (n = 9 biological replicates per genotype per experiment); experiments were repeated three times with similar results. Different letters indicate statistically significant differences among genotypes (one-way ANOVA with LSD post hoc test, P < 0.01).

We then assessed whether immune restoration correlated with changes in global *S*-nitrosylation and hydroxyl radical abundance. Biotin-switch assays showed that global *S*-nitrosylation levels were reduced in cat^+^, **fdh*^*cp3*^/cat^n4^, *fdh*^*cp3*^* flies relative to **fdh*^*cp3*^/*fdh*^*cp3*^* flies although they remained higher than Oregon-R flies (Fig. 4C). Finally, spin-trap EPR revealed elevated •OH levels in cat^+^/cat^n4^ flies compared with Oregon-R, whereas •OH in *cat^+^, *fdh*^*cp3*^/cat^n4^, *fdh*^*cp3*^* were lower than *in cat^+^/cat^n4^* flies (Fig. 4D, E). Taken together, these findings suggest that partial loss of catalase activity can alleviate nitrosative stress and restore immune competence in a GSNOR-deficient animal background.

## Discussion

The homeostatic regulation of ROS and RNS are fundamental to cellular signalling and immune competence. Disruption of this balance, such as the hyper-accumulation of SNOs following the loss of GSNOR, causes widespread physiological defects and compromised immunity in both plants and animals (Feechan et al., 2005; Liu et al., 2001). Here, by screening for suppressors of *atgsnor1-3*, we identified *CAT3* as a genetic modifier of GSNOR deficiency. Independent loss-of-function alleles of CAT3 partially restore development and reinstate resistance to both virulent and avirulent P. *syringae*. Suppression is accompanied by reduced protein *S*-nitrosylation detected by biotin-switch in plant petiole extracts, consistent with the vasculature-enriched expression domain reported for *CAT3* (Zimmermann et al., 2006). A similar effect is seen in *D. melanogaster* where whole-animal measures of global *S*-nitrosylation and hydroxyl radical abundance seen in GSNOR deficient flies revert towards wild-type levels and resistance to fungal infection is restored if catalase is reduced. Taken together, these results suggest that the level of catalase activity can determine whether GSNOR loss resolves into a pathological nitrosylative state or is buffered through ROS-GSNO chemistry.

A notable feature of plant genetics is the specificity of CAT3. Loss of *CAT1* or *CAT2* does not suppress *atgsnor1-3* phenotypes, whereas loss of CAT3 (and *CAT2* CAT3) does, arguing against a simple requirement for lowering whole-plant catalase dosage. Promoter-swap complementation further refines this conclusion: catalase activity supplied by either CAT3 or *CAT2* is sufficient to reverse suppression when driven by a 1.1 kb *cat3* promoter fragment in our assay conditions. This points to tissue context as the key determinant. CAT3 exhibits a distinct spatiotemporal expression pattern compared with *CAT1* and *CAT2*, including strong accumulation in aerial tissues such as inflorescence stems and cauline leaves and enrichment in vasculature-associated tissue (Du et al., 2008; Frugoli et al., 1996; Zimmermann et al., 2006). Notably, an earlier study (30) independently identified CAT3 (renamed ROG1) as a gsnor1 suppressor, but interpreted promoter-swap experiments differently. In that work, pROG1::CAT2 did not reverse suppression whereas pCAT2::ROG1 did, supporting a requirement for ROG1/CAT3-specific activity (Chen et al., 2020). Our promoter-swap results instead support a model in which catalase activity within the *cat3* promoter-defined expression domain is sufficient under our conditions; the differing outcomes could reflect differences in allele/background, phenotypic readouts, or transgene architecture that influence protein accumulation and enzymatic competence in specific tissues. The incomplete rescue of some traits but not others, for example, suppression of shoot architecture without restoration of root length, supports the idea that this buffering mechanism is spatially constrained and depends on local redox environments.

Our biochemical measurements suggest a mechanistic basis for this tissue-dependent suppression. Loss of CAT3 is expected to reduce H_2_O_2_ scavenging capacity in vasculature-enriched petiole tissue (Mhamdi et al., 2010; Zimmermann et al., 2006) and thereby increase the probability of •OH formation when redox-active transition metals, for example Fe^2+^ or Cu^+^, are available, *via* Fenton/iron-catalysed Haber-Weiss chemistry (Kehrer, 2000). Consistent with this, *Arabidopsis cat3* mutants showed increased •OH in the petiole relative to wild-type EPR spin-trapping assays. However, •OH does not accumulate in petiole tissue of *atgsnor1-3 cat3* despite reduced catalase activity indicating that ROS chemistry is reconfigured in the double knockout background. A likely explanation is that elevated GSNO in *atgsnor1-3* acts as a sink for •OH, leading to concurrent consumption of both reactive species and a new steady state in which neither •OH nor GSNO reaches pathological levels. Supporting this model, reconstituted Fe^2+^/H₂O₂ reactions show reciprocal loss of GSNO and hydroxyl radicals. Direct reaction of •OH with GSNO has been characterized *In vitro* (Manoj & Aravindakumar, 2000), and our data indicate that this chemistry can plausibly contribute to GSNO turnover when enzymatic control is limiting.

The ROS-GSNO buffering model provides a coherent explanation for why CAT3 loss reduces the *S*-nitrosylated protein abundance in *atgsnor1-3* petiole. In a GSNOR-deficient context, GSNO accumulation promotes transnitrosylation and sustains an expanded pool of SNO-proteins (Feechan et al., 2005; Nakamura & Lipton, 2013). If GSNO is consumed by reaction with H₂O₂-derived •OH, the GSNO reservoir would shrink, reducing the drive for widespread *S*-nitrosylation and lowering the global *S*-nitrosylated protein abundance. Importantly, the model reframes the consequences of reduced catalase activity while loss of catalase can be pro-oxidant in a wild-type background (Mhamdi et al., 2010; Willekens et al., 1997). In a GSNO-rich background, it can be self-limiting, because newly generated •OH is rapidly scavenged by GSNO. Under these conditions, GSNO functions not only as an NO reservoir but also as a reactant that can dampen oxidative radical accumulation.

The immune phenotypes are consistent with this redox buffering. GSNOR loss in plants is associated with impaired resistance and broad nitrosative imbalance (Chen et al., 2009; Feechan et al., 2005; Lee et al., 2008), and *S*-nitrosylation is known to modulate immune regulators and redox-sensitive transcriptional programmes, including components of salicylic-acid signalling (Cui, Ma, et al., 2021; Cui, Xu, et al., 2021; Yun et al., 2011). Restoration of resistance to Pst DC3000 and attenuation of the exaggerated HR in *atgsnor1-3 cat3* plants therefore align with reduced *S*-nitrosylation in petiole tissue rather than with a simple increase in oxidative stress. The requirement for catalase activity within the vasculature tissues suggests that nitroso-redox balance in specific tissues, potentially those involved in long-distance signalling or signal integration, can disproportionately shape whole-plant immune competence.

Finally, the conservation of suppression in *D. melanogaster* supports a shared underlying principle. *D. melanogaster* encodes a single catalase (Mackay & Bewley, 1989) and *fdh* encodes the functional GSNOR orthologue (Hou et al., 2011) that constrains cellular *S*-nitrosothiol levels. In this background, partial reduction of catalase activity restores survival following *B. bassiana* infection and recovers antifungal gene induction, while shifting global *S*-nitrosylation and •OH levels towards the wild-type state. Although the relevant tissues and sources of ROS/RNS likely differ between plants and insects (del Río et al., 2002; Ha et al., 2005) the parallel genetic interaction supports the idea that ROS-RNS coupling provides a robust, non-enzymatic buffering route that becomes particularly important when GSNOR-mediated GSNO turnover is compromised. Overall, our findings add a chemical dimension to nitroso-redox regulation and highlight that tuning H₂O₂ detoxification can unexpectedly mitigate nitrosative pathology across kingdoms. This principle could inform strategies to enhance crop resilience to various stresses by specifically increasing hydroxyl radical level. Likewise, it suggests that in animals lowering catalase activity may help counteract dysfunction driven by excess *S*-nitrosylation. These findings provide hint at further applications in both plant and animal health.

## Acknowledgement

We thank Prof. Matt Tinsley (University of Stirling) for providing *Beauveria bassiana*. We thank Prof. Hi Ye-qin for providing *CAT1* plant. We thank Prof. Ulrike Zentgraf for providing *CAT2* and *cat3* plants.

## Author Contribution

GJL and DJF: conceptualization; MRM, CJC, YL, THC, KB, KS, and AH: methodology; YL, THC, KB, KS, and AH: formal analysis; YL, THC, KB, KS, AH, RAH, and JYZ: investigation; GJL and CJC: resources; YL, THC, KB, KS, and AH: data curation; YL, THC, KB, KS, AH, RAH, and JYZ: validation; YL and DJF: writing – original draft; all authors except GJL: writing – review & editing; YL, THC, KB, AH, and JYZ: visualization; GJL, DJF, and CJC: supervision; GJL: project administration; GJL and AH: funding acquisition.

## Abbreviations

2×35S: Double CaMV 35S promoter
•OH: Hydroxyl free radical
CaMV: Cauliflower mosaic virus
Col-0: Columbia-0 (Arabidopsis accession)
CRISPR: Clustered regularly interspaced short palindromic repeats
DC3000: *Pseudomonas syringae* pv. *tomato* strain DC3000
DNA: Deoxyribonucleic acid
Drs: *Drosomycin*
EMS: Ethyl methanesulfonate
EPR: Electron paramagnetic resonance
Fe²⁺: Ferrous iron
FeSO₄: Ferrous sulfate
fdh: *formaldehyde dehydrogenase* gene
GSNO: *S*-nitrosoglutathione
GSNOR: *S*-nitrosoglutathione reductase
H_2_O_2_: Hydrogen peroxide
HR: Hypersensitive response
NO: Nitric oxide
PCR: Polymerase chain reaction
Pst: *Pseudomonas syringae* pv. *Tomato*
PTM: Post-translational modification
qPCR: Quantitative PCR
RNS: Reactive nitrogen species
ROS: Reactive oxygen species
SNO: *S*-nitrosothiol
Trx: Thioredoxin
TrxR: Thioredoxin reductase
avrB: Avirulence gene *avrB*

## Supplementary materials

**Fig. S1.**
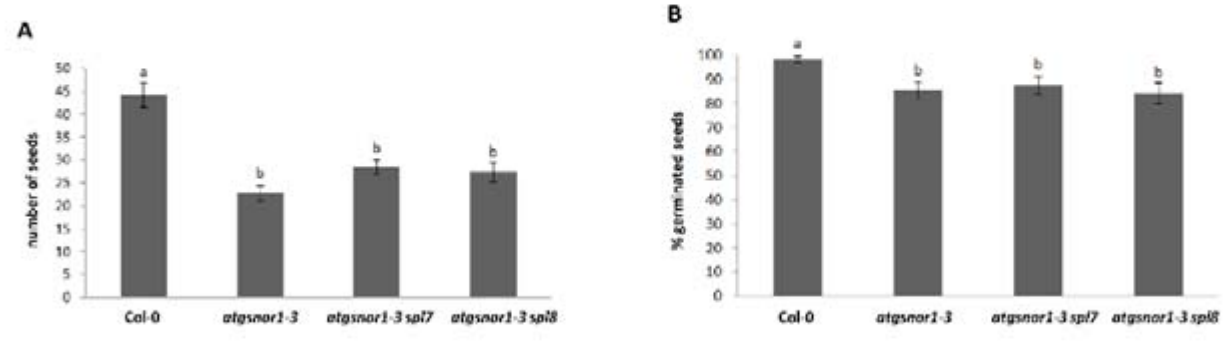
Seed set and germination are not restored in *atgsnor1-3* suppressor lines. (A) Average number of seeds per silique in Col-0, *atgsnor1-3*, *atgsnor1-3 spl7* and *atgsnor1-3 spl8*, values are means ± SE (n = 20 siliques). (B) Percentage germination of seeds from the same genotypes (10 seeds per replicate). Values are means ± SE. Different letters indicate significant differences among genotypes (P < 0.01, Duncan’s multiple range test).

**Fig. S2.**
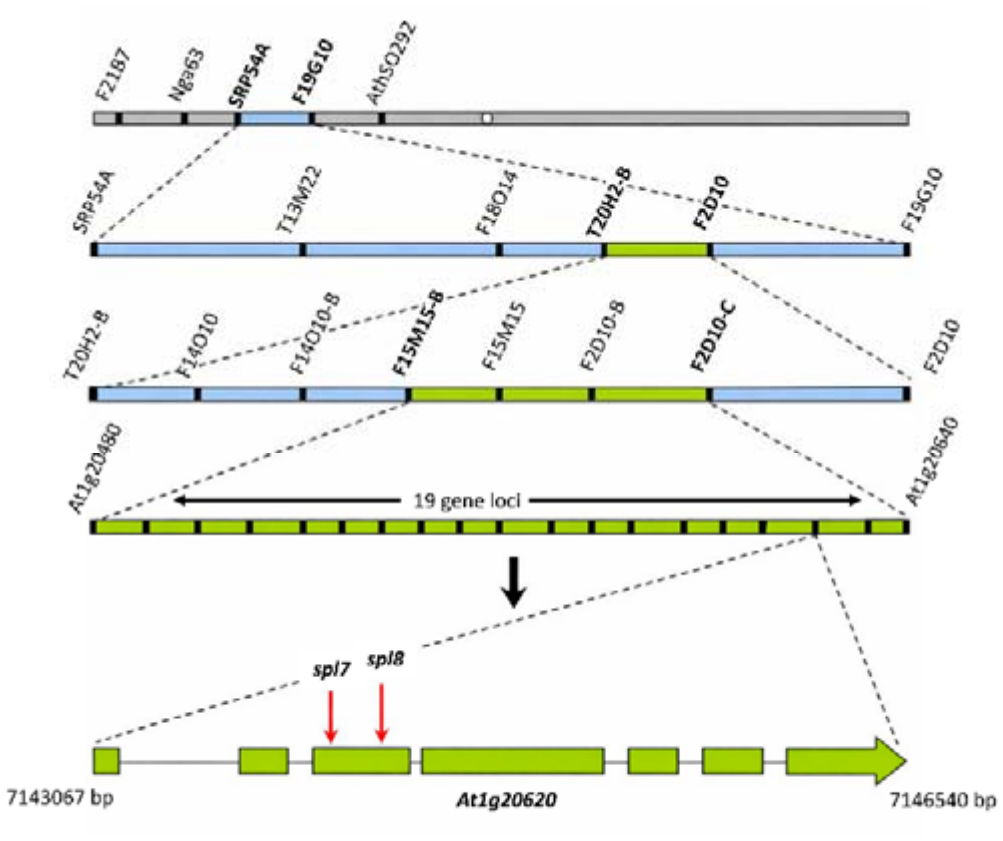
Schematic representation of the mapping strategy used to identify the *spl7*/spl8 lesion. The locus was mapped to chromosome 1 between SRP54A and F19G10, then narrowed by high resolution mapping (blue/green bars) to a ∼60 kb interval containing 19 annotated genes, which were sequenced.

**Fig. S3.**
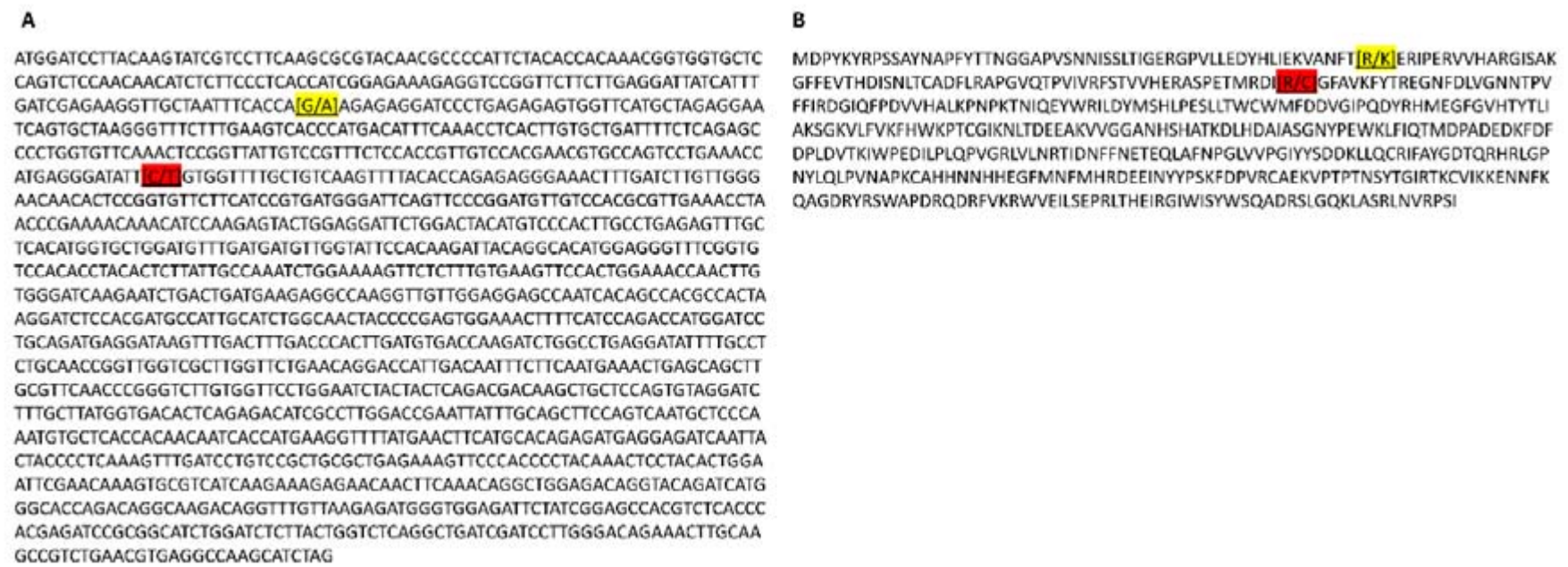
Independent point mutations in *CAT3* underlie *spl7* and *spl8*. (A) Coding sequence of *CAT3* (At1g20620), with the *spl7* and *spl8* nucleotide substitutions highlighted (yellow and red, respectively). (B) Predicted CAT3 protein sequence with the corresponding amino-acid changes highlighted. The *spl7* mutation causes an Arg (R) to Lys (K) substitution, whereas *spl8* causes an Arg (R) to Cys (C) substitution.

**Fig. S4.**
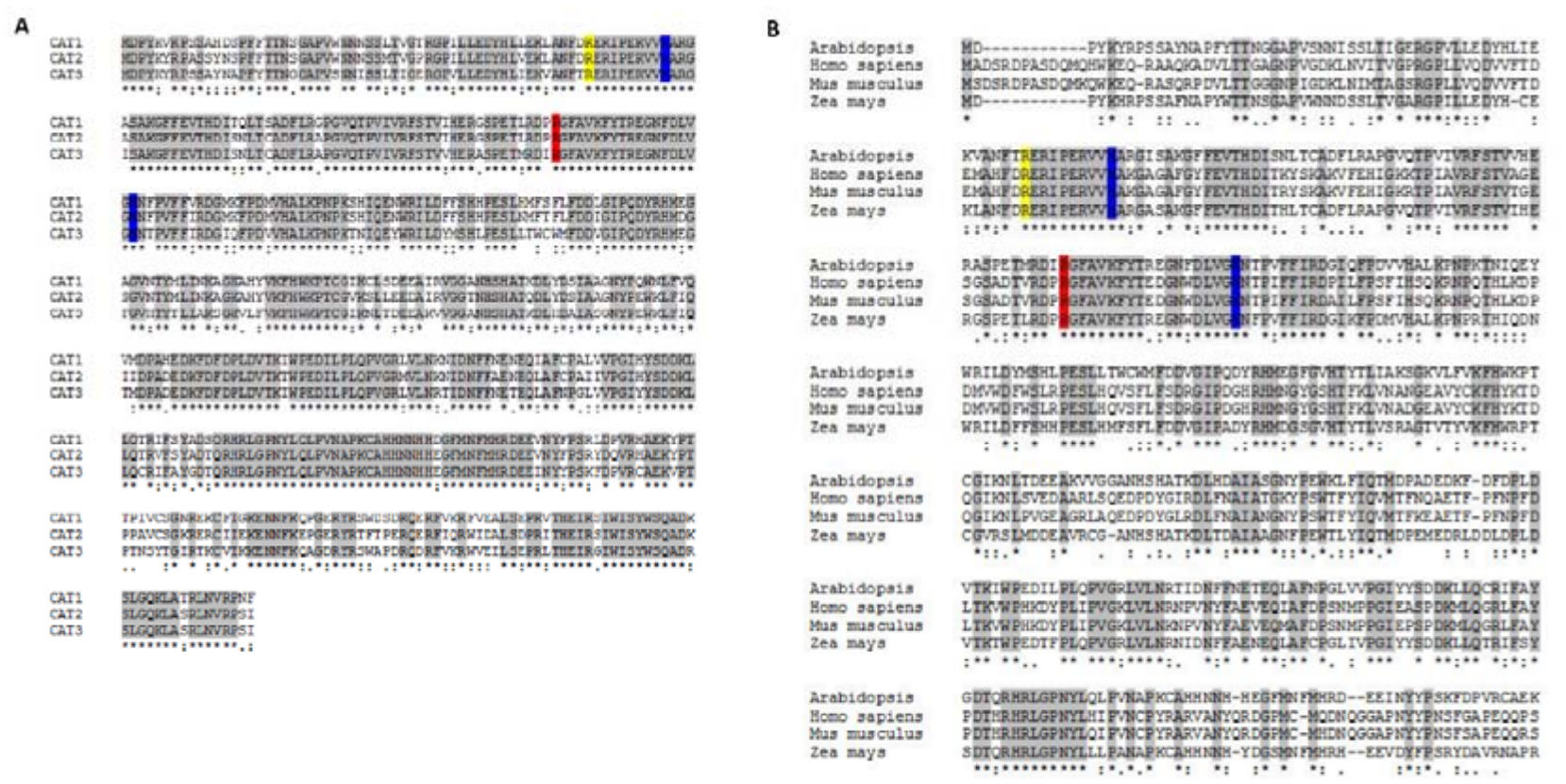
The *spl7* and *spl8* substitutions occur at conserved catalase residues. (A) Multiple sequence alignment of *Arabidopsis CAT1*, *CAT2* and CAT3. Positions of the *spl7* and *spl8* substitutions are highlighted (yellow and red, respectively); conserved active-site residues are highlighted in blue. (B) Alignment of catalases from *Arabidopsis* CAT3, *Homo sapiens, Mus musculus* and *Zea mays*. The *spl7*/spl8 positions and active-site residues are highlighted as in (A). Asterisks (*) indicate identical residues.

**Fig. S5.**
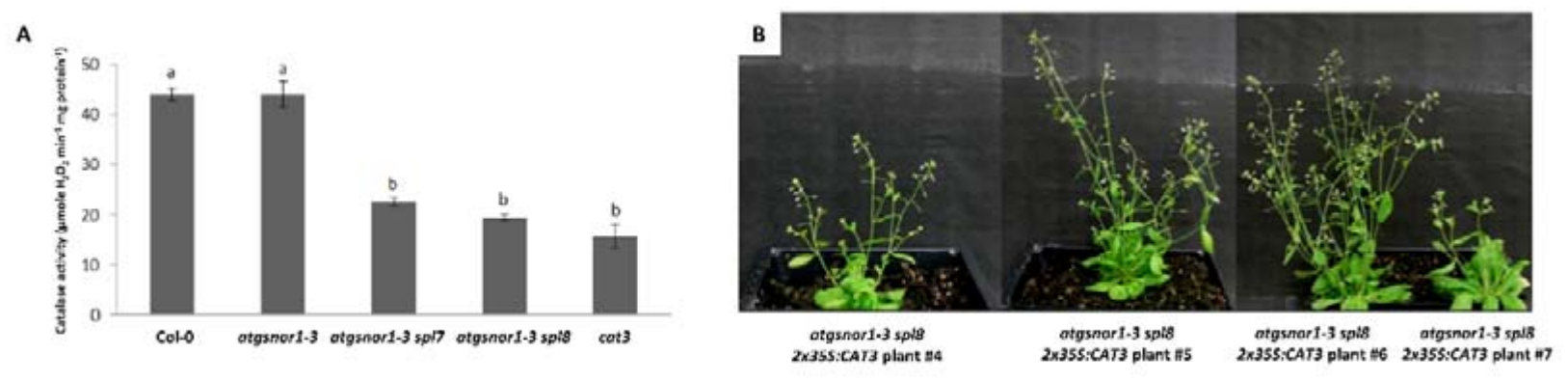
Catalase activity is reduced in spl suppressors, and 35S-driven CAT3 does not fully reverse suppression. (A) Total catalase activity in leaf extracts from 10-week-old plants of the indicated genotypes. Values are means ± SE (n = 5 plants per genotype per experiment, except *cat3* where n = 4), from three independent experiments. Different letters indicate significant differences among genotypes (P < 0.01, Duncan’s multiple range test). (B) Representative images of independent 8-week-old *atgsnor1-3 spl8* lines expressing 2x35S::CAT3.

**Fig. S6.**
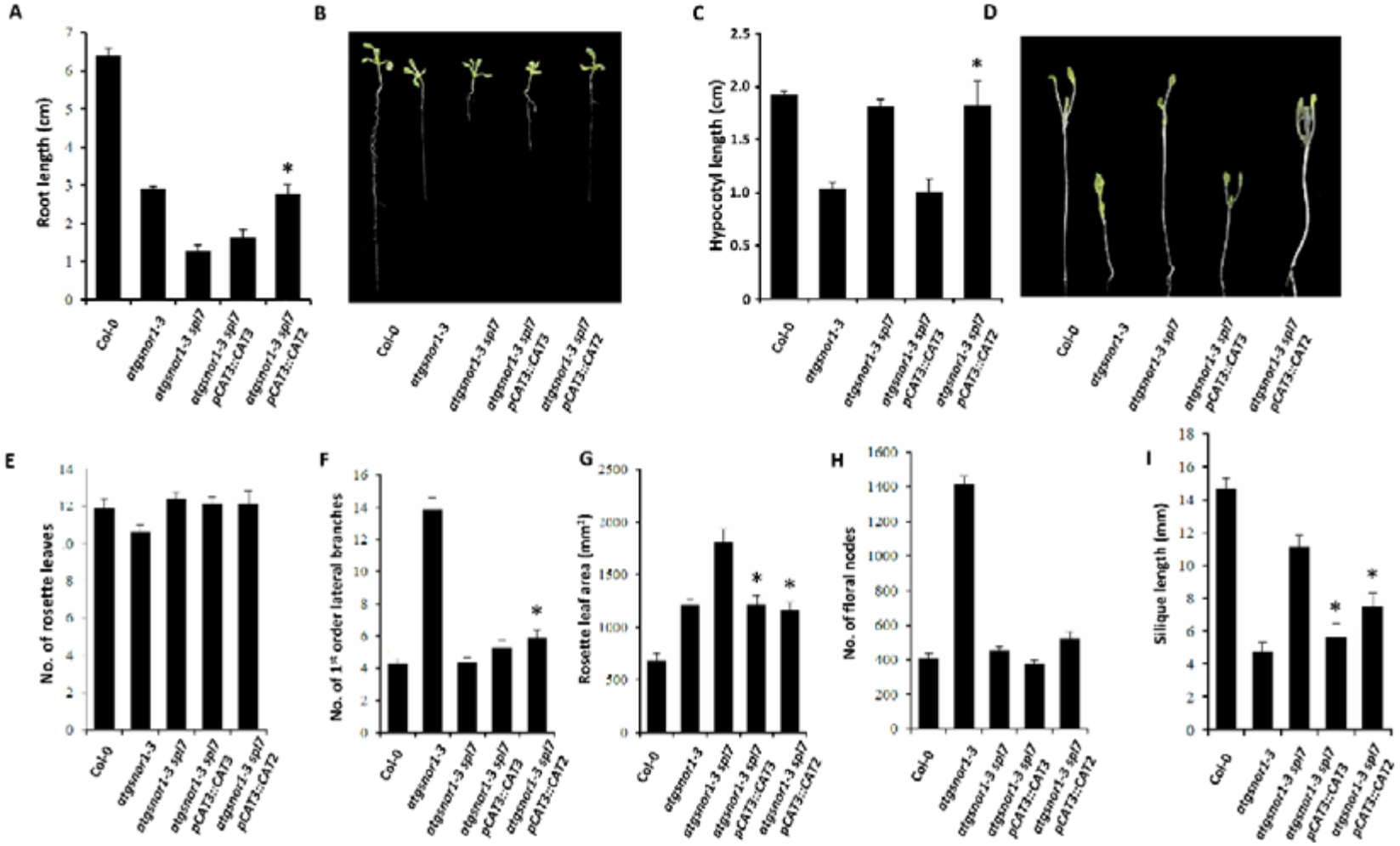
Additional developmental phenotypes of *pCAT3* complementation lines in the *atgsnor1-3 spl7* background. (A, B) Primary root length of 10-day-old seedlings: (A) quantification and (B) representative images. (C, D) Hypocotyl length of 10-day-old dark-grown seedlings: (C) quantification and (D) representative images. (E–H) Quantification of adult traits, including: (E) number of rosette leaves, (F) number of first-order lateral branches, (G) number of floral nodes and (H) silique length, for Col-0, *atgsnor1-3*, *atgsnor1-3 spl7*, and *atgsnor1-3 spl7* lines complemented with *pCAT3::CAT3 or pCAT3::CAT2*. For (A) and (C), 12 seedlings per genotype per experiment were analysed and experiments were repeated three times; values are means ± SE. Asterisks indicate significant differences relative to *atgsnor1-3* (P < 0.05, one-way ANOVA with post hoc multiple comparisons).

**Fig. S7.**
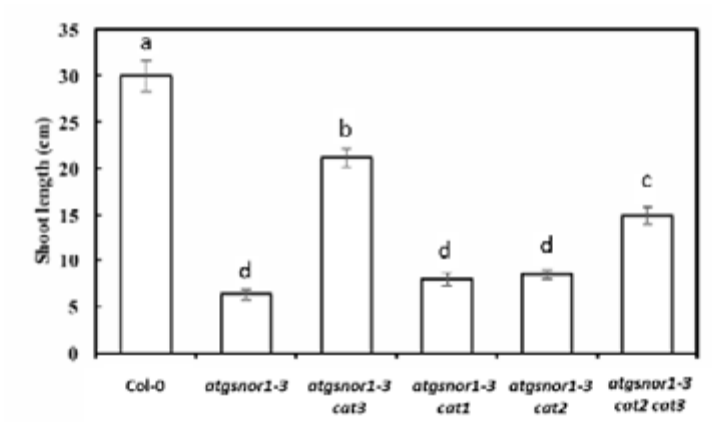
Loss of CAT3 suppresses *atgsnor1-3* dwarfism. Shoot length of the 8-week-old *Arabidopsis* with indicated genotypes, values are means ± SE (n = 8). Values with different letters are significantly different (P < 0.01, one-way ANOVA with LSD post hoc test).

**Fig. S8.**
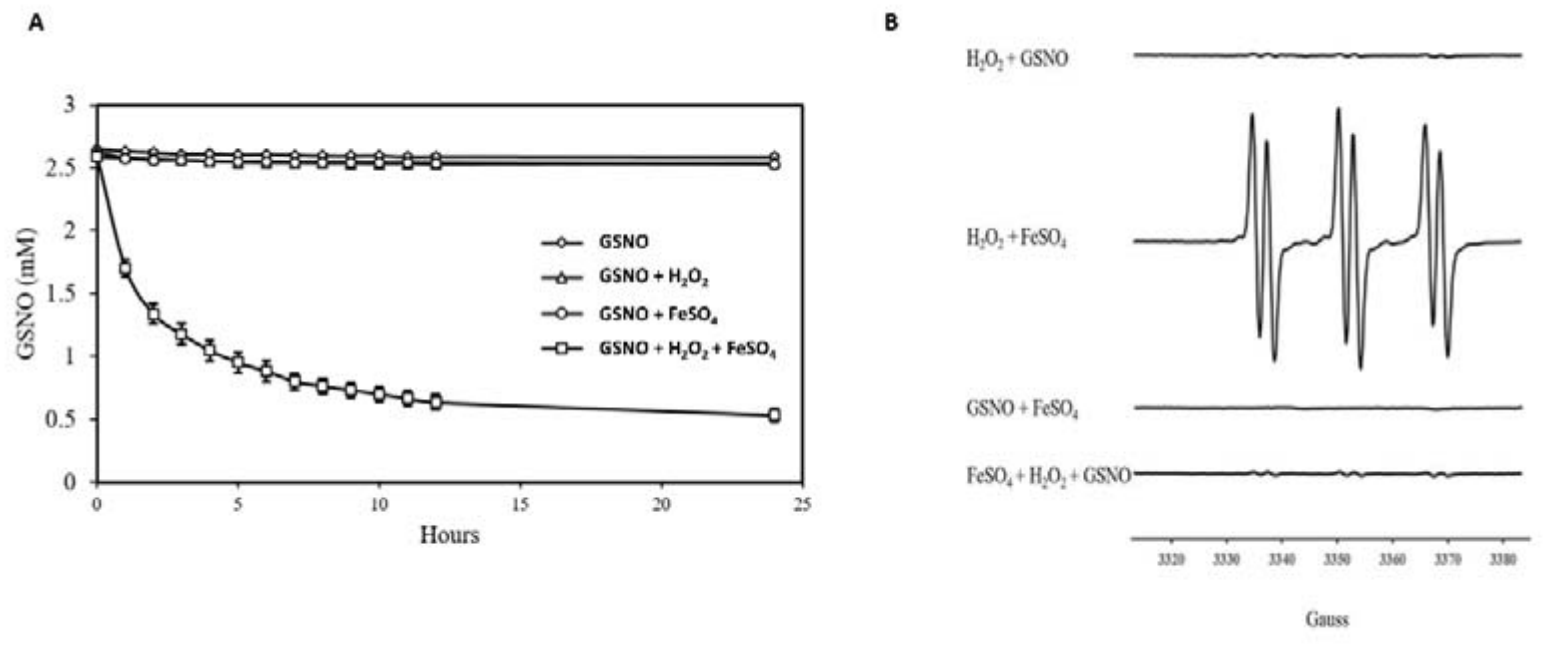
GSNO and Fenton-derived hydroxyl radicals mutually quench each other *In vitro*. (A) Time-course of GSNO abundance in reaction mixtures containing GSNO alone or GSNO supplemented with H_2_O_2_, FeSO_4_, or both H_2_O_2_ and FeSO_4_ (Fenton conditions), values are means ± SE from three independent experiments. (B) Spectra of the hydroxyl-sensitive spin trap 4-POBN (α-(4-pyridyl-1-oxide)-N-tert-butylnitrone) after incubation with the stated chemical combinations.

**Fig. S9.**
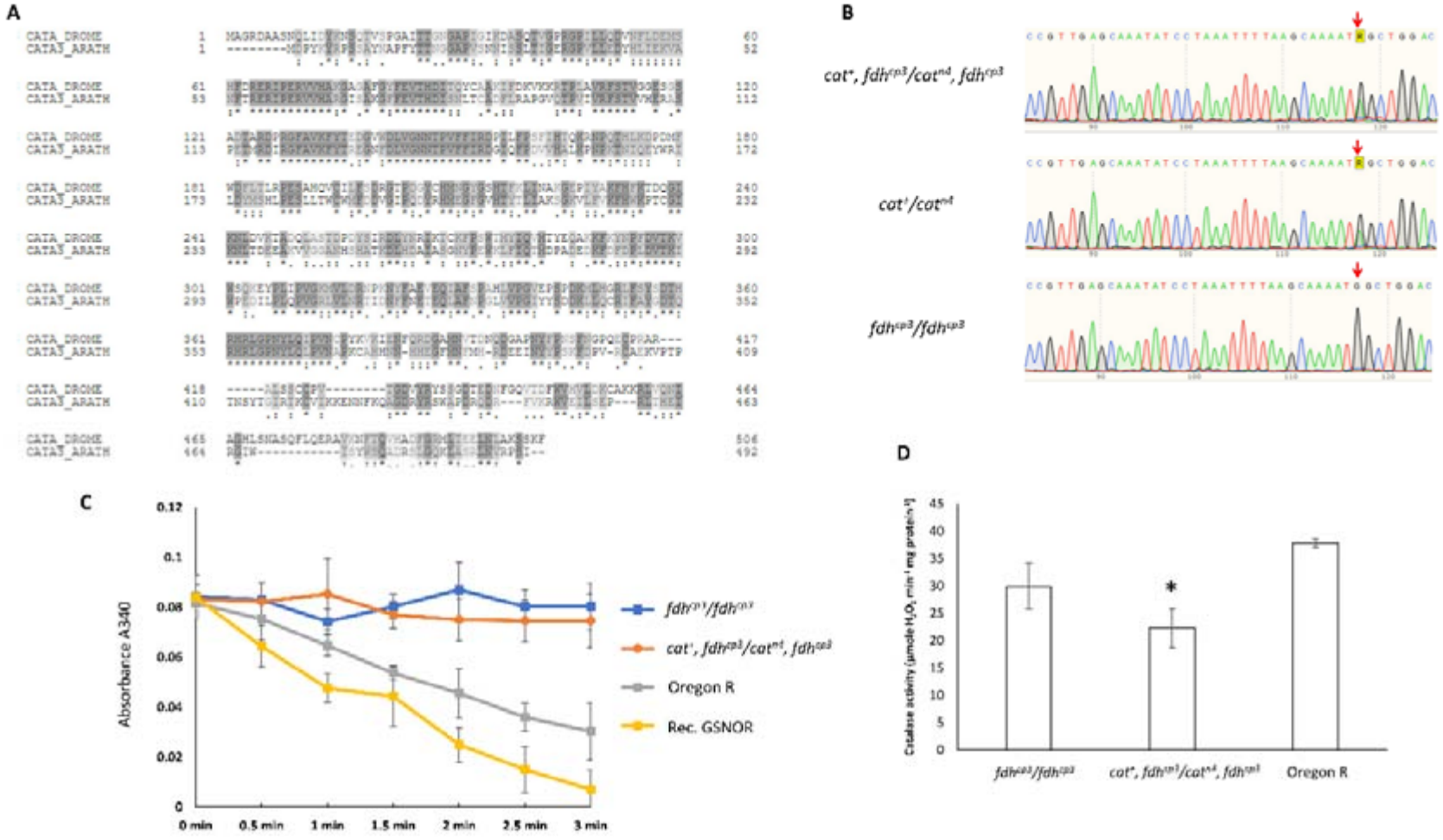
Genotyping and enzymatic characterisation of *Drosophila melanogaster* lines. (A) Protein sequence alignment of *Drosophila catalase* (CATA_DROME) and *Arabidopsis* CAT3 (CAT3_ARATH). Asterisks (*) indicate identical residues. (B) Sanger sequencing chromatograms of the cat locus in the indicated genotypes. Red arrows indicate the mutation site. Overlapping G (black) and A (green) peaks in the upper two chromatograms indicate heterozygosity for the catⁿ⁴ allele, whereas a single G peak is observed in the *fdh*^cp3^/*fdh*^cp3^ control. The highlighted R denotes the IUPAC ambiguity code for A/G. (C) GSNOR activity assay measured as NADH consumption in protein extracts from Oregon-R, *fdh*^*cp3*^/*fdh*^*cp3*^ and cat^+^, *fdh*^*cp3*^/cat^n4^, *fdh*^*cp3*^ flies; recombinant GSNOR (Rec. GSNOR) is included as a positive control. Values are mean ± SD (n = 3 per group per experiment), and the experiment was repeated three times. (D) Catalase activity in protein extracts from the indicated fly genotypes. Values are means ± SD (n = 12 per group per experiment), and the experiment was repeated three times. An asterisk indicates a significant difference relative to *fdh*^*cp3*^/*fdh*^*cp3*^ (P < 0.05, one-way ANOVA with Dunnett’s multiple comparisons test).

**Table S1.**
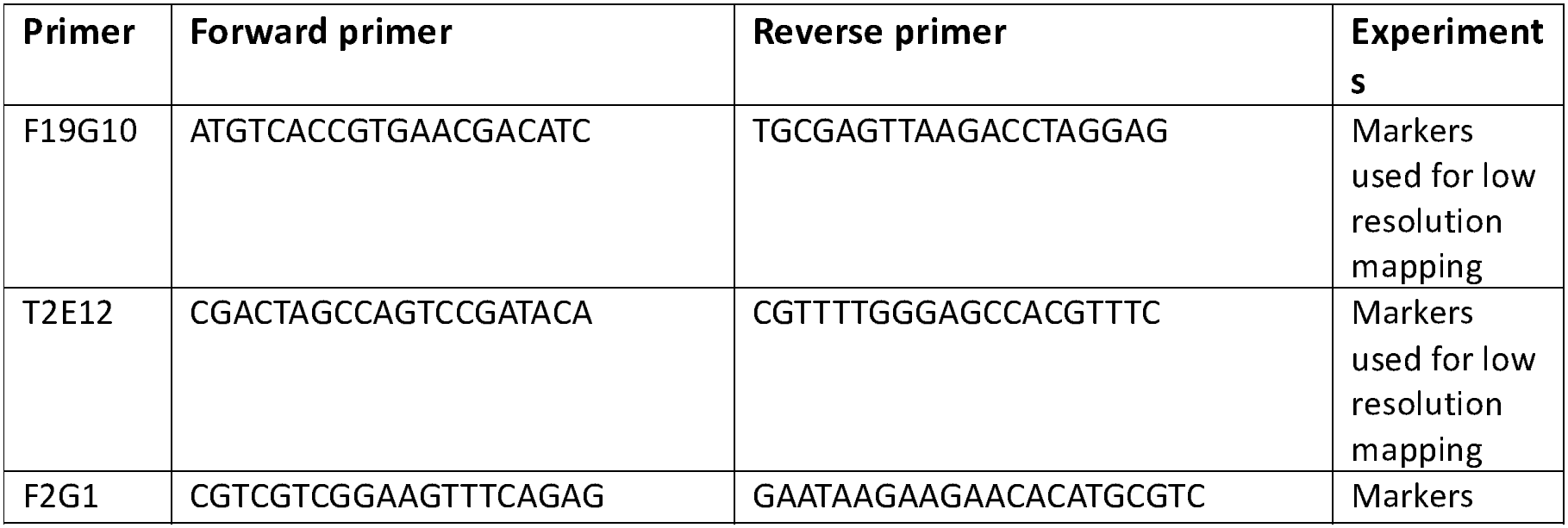
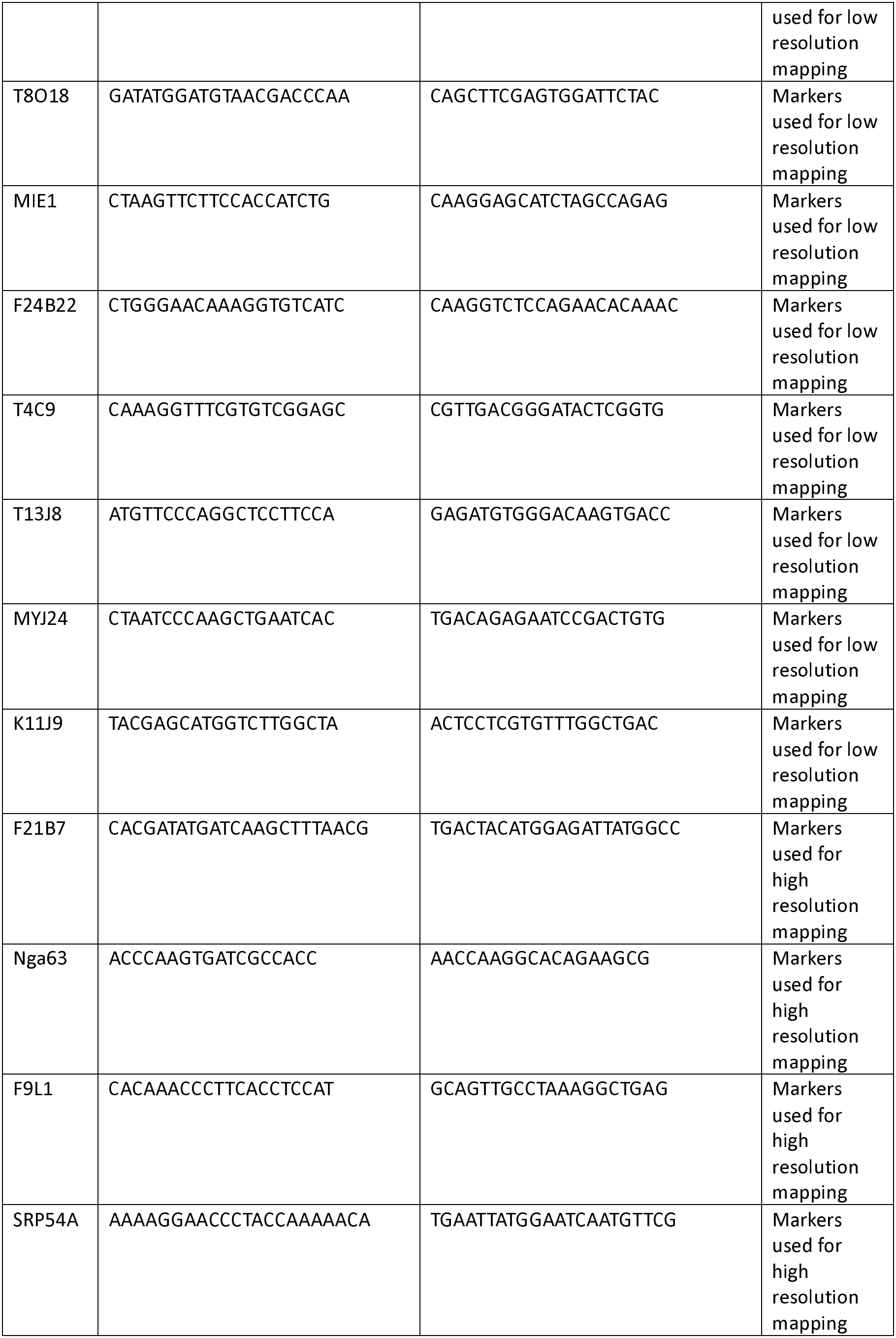
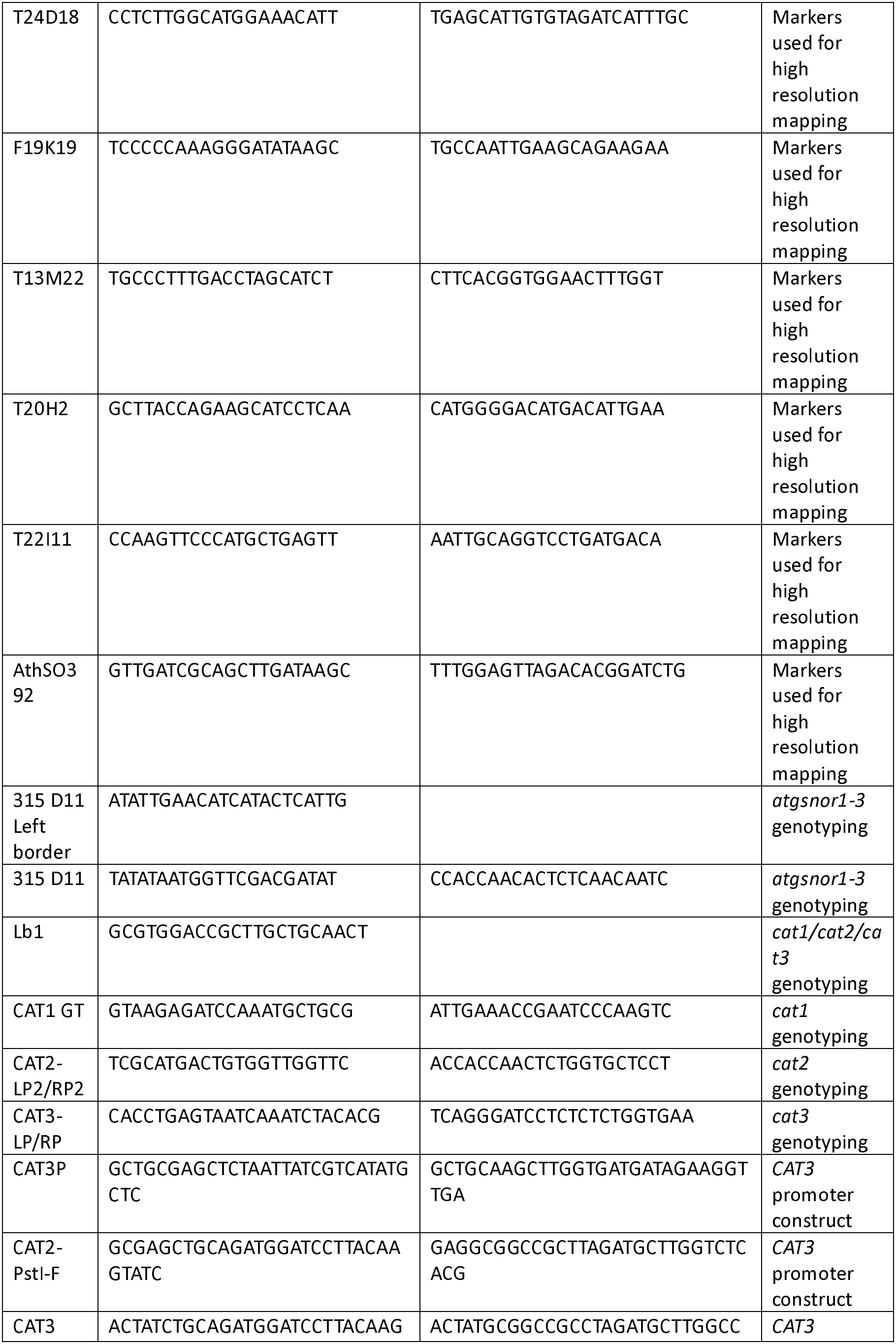
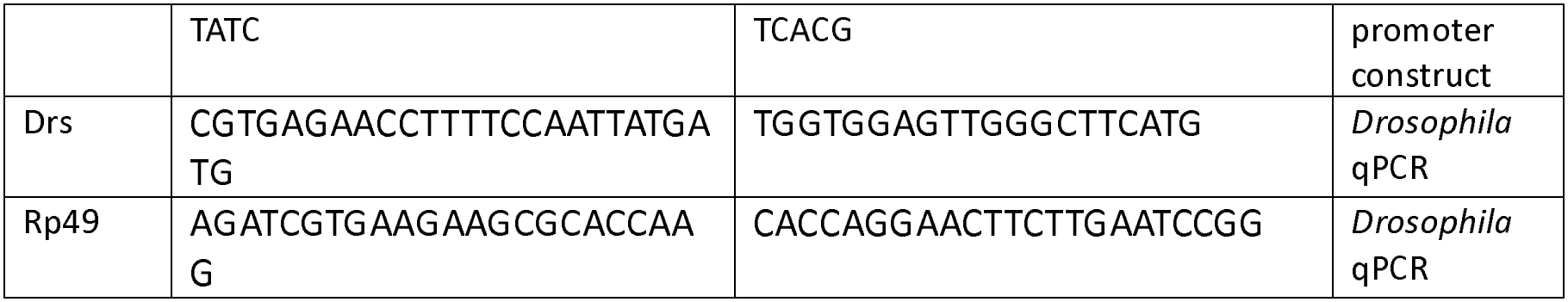
Primer sequences used in the study.

**Table S2.** List of *Arabidopsis* wild-type and mutant lines used in this study.

| **Line** | **Source** | **Reference** |
|---|---|---|
| Col-0 | NASC |  |
| *cat1* | Ye-qin Hi, Wuhan, China | (Hu et al., 2010) |
| *cat2* | Ulrike Zentgraf, Tüebingen, Germany | (Hu et al., 2010) |
| *cat3* | Ulrike Zentgraf, Tüebingen, Germany | (Hu et al., 2010) |
| *atgsnor1-3* | Gary Loake, Edinburgh, UK | (Feechan et al., 2005) |

**Table S3.** List of *Drosophila* mutant lines used in this study.

| **Strain No.** | **Genotype** | **Source** | **Reference** |
|---|---|---|---|
| #905 | *fdh<sup>cp3</sup>/fdh<sup>cp3</sup>* | Finnegan lab | (Homem et al., 2027) |
| #973 | *cat<sup>n4</sup>, fdh<sup>cp3</sup>/Tm3 Sb<sup>1</sup>, Ser<sup>1</sup>* | Finnegan lab |  |
| #974 | Wild type Oregon R | Finnegan lab |  |
| #984 | *cat<sup>n4</sup>/TM3 Sb<sup>1</sup>, Ser<sup>1</sup>* | Finnegan lab | Kyoto Stock Centre #101586 |

## Reference

Airaki, M., Sánchez-Moreno, L., Leterrier, M., Barroso, J. B., Palma, J. M., & Corpas, F. J. (2011). Detection and quantification of *S*-nitrosoglutathione (GSNO) in pepper (Capsicum annuum L.) plant organs by LC-ES/MS. Plant Cell Physiol, 52(11), 2006–2015. 10.1093/pcp/pcr133

Astier, J., Rasul, S., Koen, E., Manzoor, H., Besson-Bard, A., Lamotte, O., Jeandroz, S., Durner, J., Lindermayr, C., & Wendehenne, D. (2011). *S*-nitrosylation: An emerging post-translational protein modification in plants. Plant Science, 181(5), 527–533. 10.1016/j.plantsci.2011.02.011

Benhar, M., Forrester, M. T., Hess, D. T., & Stamler, J. S. (2008). Regulated protein denitrosylation by cytosolic and mitochondrial thioredoxins. Science, 320(5879), 1050–1054. 10.1126/science.1158265

Benhar, M., Forrester, M. T., & Stamler, J. S. (2009). Protein denitrosylation: enzymatic mechanisms and cellular functions. Nat Rev Mol Cell Biol, 10(10), 721–732. 10.1038/nrm2764

Bradford, M. M. (1976). A rapid and sensitive method for the quantitation of microgram quantities of protein utilizing the principle of protein-dye binding. Anal Biochem, 72, 248–254. 10.1016/0003-2697(76)90527-3

Broniowska, K. A., Diers, A. R., & Hogg, N. (2013). *S*-nitrosoglutathione. Biochim Biophys Acta, 1830(5), 3173–3181. 10.1016/j.bbagen.2013.02.004

Chelikani, P., Fita, I., & Loewen, P. C. (2004). Diversity of structures and properties among catalases. Cellular and Molecular Life Sciences CMLS, 61, 192–208.

Chen, L., Wu, R., Feng, J., Feng, T., Wang, C., Hu, J., Zhan, N., Li, Y., Ma, X., Ren, B., Zhang, J., Song, C. P., Li, J., Zhou, J. M., & Zuo, J. (2020). Transnitrosylation Mediated by the Non-canonical Catalase ROG1 Regulates Nitric Oxide Signaling in Plants. Dev Cell, 53(4), 444–457.e445. 10.1016/j.devcel.2020.03.020

Chen, R., Sun, S., Wang, C., Li, Y., Liang, Y., An, F., Li, C., Dong, H., Yang, X., Zhang, J., & Zuo, J. (2009). The *Arabidopsis* PARAQUAT RESISTANT2 gene encodes an *S*-nitrosoglutathione reductase that is a key regulator of cell death. Cell Res, 19(12), 1377–1387. 10.1038/cr.2009.117

Clough, S. J., & Bent, A. F. (1998). Floral dip: a simplified method for *Agrobacterium*-mediated transformation of *Arabidopsis* thaliana. Plant J, 16(6), 735–743. 10.1046/j.1365-313x.1998.00343.x

Contento, A. L., & Bassham, D. C. (2010). Increase in catalase-3 activity as a response to use of alternative catabolic substrates during sucrose starvation. Plant Physiology and Biochemistry, 48(4), 232–238. 10.1016/j.plaphy.2010.01.004

Cui, B., Ma, X., Li, Y., Zhou, Y., Ju, X., Hussain, A., Umbreen, S., Yuan, B., Tabassum, A., Lubega, J., Shan, W., Loake, G. J., & Pan, Q. (2021). Perturbations in nitric oxide homeostasis promote *Arabidopsis* disease susceptibility towards Phytophthora parasitica. Molecular Plant Pathology, 22(9), 1134–1148. 10.1111/mpp.13102

Cui, B., Xu, S., Li, Y., Umbreen, S., Frederickson, D., Yuan, B., Jiang, J., Liu, F., Pan, Q., & Loake, G. J. (2021). The *Arabidopsis* zinc finger proteins SRG2 and SRG3 are positive regulators of plant immunity and are differentially regulated by nitric oxide. New Phytologist, 230(1), 259–274. 10.1111/nph.16993

del Río, L. A., Corpas, F. J., Sandalio, L. M., Palma, J. M., Gómez, M., & Barroso, J. B. (2002). Reactive oxygen species, antioxidant systems and nitric oxide in peroxisomes. Journal of Experimental Botany, 53(372), 1255–1272. 10.1093/jexbot/53.372.1255

Du, Y.-Y., Wang, P.-C., Chen, J., & Song, C.-P. (2008). Comprehensive Functional Analysis of the Catalase Gene Family in *Arabidopsis* thaliana. Journal of Integrative Plant Biology, 50(10), 1318–1326. 10.1111/j.1744-7909.2008.00741.x

Feechan, A., Kwon, E., Yun, B. W., Wang, Y., Pallas, J. A., & Loake, G. J. (2005). A central role for *S*-nitrosothiols in plant disease resistance. Proc Natl Acad Sci U S A, 102(22), 8054–8059. 10.1073/pnas.0501456102

Fehlbaum, P., Bulet, P., Michaut, L., Lagueux, M., Broekaert, W. F., Hetru, C., & Hoffmann, J. A. (1994). Insect immunity. Septic injury of Drosophila induces the synthesis of a potent antifungal peptide with sequence homology to plant antifungal peptides. J Biol Chem, 269(52), 33159–33163.

Feng, J., Chen, L., & Zuo, J. (2019). Protein *S*-nitrosylation in plants: Current progresses and challenges. Journal of Integrative Plant Biology, 61(12), 1206–1223. 10.1111/jipb.12780

Fenton, H. J. H. (1894). LXXIII.—Oxidation of tartaric acid in presence of iron [10.1039/CT8946500899]*. Journal of the Chemical Society, Transactions*, *65*(0), 899-910. https://doi.org/10.1039/CT8946500899

Frugoli, J. A., Zhong, H. H., Nuccio, M. L., McCourt, P., McPeek, M. A., Thomas, T. L., & McClung, C. R. (1996). Catalase is encoded by a multigene family in *Arabidopsis* thaliana (L.) Heynh. Plant Physiol, 112(1), 327–336. 10.1104/pp.112.1.327

Fry, S. C. (1998). Oxidative scission of plant cell wall polysaccharides by ascorbate-induced hydroxyl *radicals*. Biochem J, 332 ( Pt 2)(Pt 2), 507-515. 10.1042/bj3320507

Goth, L., & Eaton, J. W. (2000). Hereditary catalase deficiencies and increased risk of diabetes. The lancet, 356(9244), 1820–1821. 10.1016/S0140-6736(00)03238-4

Griswold, C. M., Matthews, A. L., Bewley, K. E., & Mahaffey, J. W. (1993). Molecular characterization and rescue of acatalasemic mutants of Drosophila melanogaster. Genetics, 134(3), 781–788. 10.1093/genetics/134.3.781

Gupta, K. J., Kaladhar, V. C., Fitzpatrick, T. B., Fernie, A. R., Møller, I. M., & Loake, G. J. (2022). Nitric oxide regulation of plant metabolism. Mol Plant, 15(2), 228–242. 10.1016/j.molp.2021.12.012

Ha, E.-M., Oh, C.-T., Bae, Y. S., & Lee, W.-J. (2005). A Direct Role for Dual Oxidase in Drosophila Gut Immunity. Science, 310(5749), 847–850. doi:10.1126/science.1117311

Hart, T. W. (1985). Some observations concerning the *S*-nitroso and S-phenylsulphonyl derivatives of L-cysteine and glutathione. Tetrahedron Letters, 26(16), 2013–2016. 10.1016/S0040-4039(00)98368-0

Hellens, R. P., Edwards, E. A., Leyland, N. R., Bean, S., & Mullineaux, P. M. (2000). pGreen: a versatile and flexible binary Ti vector for *Agrobacterium*-mediated plant transformation. Plant Mol Biol, 42(6), 819–832. 10.1023/a:1006496308160

Hess, D. T., Matsumoto, A., Kim, S. O., Marshall, H. E., & Stamler, J. S. (2005). Protein *S*-nitrosylation: purview and parameters. Nat Rev Mol Cell Biol, 6(2), 150–166. 10.1038/nrm1569

Ho, Y.-S., Xiong, Y., Ma, W., Spector, A., & Ho, D. S. (2004). Mice Lacking Catalase Develop Normally but Show Differential Sensitivity to Oxidant Tissue Injury*\**. Journal of Biological Chemistry, 279(31), 32804–32812. 10.1074/jbc.M404800200

Homem, R. A., Kanchanawatee, K., Li, Y., Chang, T.-H., Zheng, J., Finnegan, D. J., & Loake, G. J. (2027). *S*-nitrosylation of the CLIP-protease, Persephone, Regulates Drosophila innate immunity. Insect Biochemistry and Molecular Biology, 197, 104710. 10.1016/j.ibmb.2026.104710

Hou, Q., Jiang, H., Zhang, X., Guo, C., Huang, B., Wang, P., Wang, T., Wu, K., Li, J., Gong, Z., Du, L., Liu, Y., Liu, L., & Chen, C. (2011). Nitric oxide metabolism controlled by formaldehyde dehydrogenase (fdh, homolog of mammalian GSNOR) plays a crucial role in visual pattern memory in Drosophila. Nitric Oxide, 24(1), 17–24. 10.1016/j.niox.2010.09.007

Hu, Y. Q., Liu, S., Yuan, H. M., Li, J., Yan, D. W., Zhang, J. F., & Lu, Y. T. (2010). Functional comparison of catalase genes in the elimination of photorespiratory H2O2 using promoter-and 3’-untranslated region exchange experiments in the *Arabidopsis cat2* photorespiratory mutant. Plant Cell Environ, 33(10), 1656–1670. 10.1111/j.1365-3040.2010.02171.x

Jaffrey, S. R., & Snyder, S. H. (2001). The biotin switch method for the detection of *S*-nitrosylated proteins. Sci STKE, 2001(86), pl1. 10.1126/stke.2001.86.pl1

Kehrer, J. P. (2000). The Haber–Weiss reaction and mechanisms of toxicity. Toxicology, 149(1), 43–50. 10.1016/S0300-483X(00)00231-6

Kneeshaw, S., Gelineau, S., Tada, Y., Loake, G. J., & Spoel, S. H. (2014). Selective protein denitrosylation activity of Thioredoxin-h5 modulates plant Immunity. Mol Cell, 56(1), 153–162. 10.1016/j.molcel.2014.08.003

Lee, U., Wie, C., Fernandez, B. O., Feelisch, M., & Vierling, E. (2008). Modulation of nitrosative stress by *S*-nitrosoglutathione reductase is critical for thermotolerance and plant growth in *Arabidopsis*. Plant Cell, 20(3), 786–802. 10.1105/tpc.107.052647

Liu, L., Hausladen, A., Zeng, M., Que, L., Heitman, J., & Stamler, J. S. (2001). A metabolic enzyme for *S*-nitrosothiol conserved from bacteria to humans. Nature, 410(6827), 490–494. 10.1038/35068596

Liu, L., Yan, Y., Zeng, M., Zhang, J., Hanes, M. A., Ahearn, G., McMahon, T. J., Dickfeld, T., Marshall, H. E., Que, L. G., & Stamler, J. S. (2004). Essential roles of *S*-nitrosothiols in vascular homeostasis and endotoxic shock. Cell, 116(4), 617–628. 10.1016/s0092-8674(04)00131-x

Livak, K. J., & Schmittgen, T. D. (2001). Analysis of relative gene expression data using real-time quantitative PCR and the 2(-Delta Delta C(T)) Method. Methods, 25(4), 402–408. 10.1006/meth.2001.1262

Loreto, F., & Velikova, V. (2001). Isoprene Produced by Leaves Protects the Photosynthetic Apparatus against Ozone Damage, Quenches Ozone Products, and Reduces Lipid Peroxidation of Cellular Membranes. Plant Physiology, 127(4), 1781–1787. 10.1104/pp.010497

Loreto, F., & Velikova, V. (2001). Isoprene produced by leaves protects the photosynthetic apparatus against ozone damage, quenches ozone products, and reduces lipid peroxidation of cellular membranes. Plant Physiol, 127(4), 1781–1787.

Mackay, W. J., & Bewley, G. C. (1989). The genetics of catalase in Drosophila melanogaster: isolation and characterization of acatalasemic mutants. Genetics, 122(3), 643–652. 10.1093/genetics/122.3.643

Manoj, V. M., & Aravindakumar, C. T. (2000). Hydroxyl radical induced decomposition of *S*-nitrosoglutathione. Chemical Communications(23), 2361-2362.

Mhamdi, A., Queval, G., Chaouch, S., Vanderauwera, S., Van Breusegem, F., & Noctor, G. (2010). Catalase function in plants: a focus on *Arabidopsis* mutants as stress-mimic models. Journal of Experimental Botany, 61(15), 4197–4220. 10.1093/jxb/erq282

Michael, T. P., & McClung, C. R. (2002). Phase-specific circadian clock regulatory elements in *Arabidopsis*. Plant Physiol, 130(2), 627–638. 10.1104/pp.004929

Moldogazieva, N. T., M., M. I., B., F. N., & and Lutsenko, S. V. (2018). ROS and RNS signalling: adaptive redox switches through oxidative/nitrosative protein modifications. Free Radical Research, 52(5), 507–543. 10.1080/10715762.2018.1457217

Nakamura, T., & Lipton, S. A. (2013). Emerging Role of Protein-Protein Transnitrosylation in Cell Signaling Pathways. Antioxidants & Redox Signaling, 18(3), 239–249. 10.1089/ars.2012.4703

Orr, W. C., Arnold, L. A., & Sohal, R. S. (1992). Relationship between catalase activity, life span and some parameters associated with antioxidant defenses in Drosophila melanogaster. Mech Ageing Dev, 63(3), 287–296. 10.1016/0047-6374(92)90006-y

Que, L. G., Liu, L., Yan, Y., Whitehead, G. S., Gavett, S. H., Schwartz, D. A., & Stamler, J. S. (2005). Protection from Experimental Asthma by an Endogenous Bronchodilator. Science, 308(5728), 1618–1621. doi:10.1126/science.1108228

Renew, S., Heyno, E., Schopfer, P., & Liszkay, A. (2005). Sensitive detection and localization of hydroxyl radical production in cucumber roots and *Arabidopsis* seedlings by spin trapping electron paramagnetic resonance spectroscopy. The Plant Journal, 44(2), 342–347. 10.1111/j.1365-313X.2005.02528.x

Rhee, S. G. (1999). Redox signaling: hydrogen peroxide as intracellular messenger. Exp Mol Med, 31(2), 53–59. 10.1038/emm.1999.9

Rizza, S., Cardaci, S., Montagna, C., Di Giacomo, G., De Zio, D., Bordi, M., Maiani, E., Campello, S., Borreca, A., Puca, A. A., Stamler, J. S., Cecconi, F., & Filomeni, G. (2018). *S*-nitrosylation drives cell senescence and aging in mammals by controlling mitochondrial dynamics and mitophagy. Proc Natl Acad Sci U S A, 115(15), E3388–e3397. 10.1073/pnas.1722452115

Romeo, Y., & Lemaitre, B. (2008). Drosophila immunity: methods for monitoring the activity of Toll and Imd signaling pathways. Methods Mol Biol, 415, 379–394. 10.1007/978-1-59745-570-1_22

Rosso, M. G., Li, Y., Strizhov, N., Reiss, B., Dekker, K., & Weisshaar, B. (2003). An *Arabidopsis* thaliana T-DNA mutagenized population (GABI-Kat) for flanking sequence tag-based reverse genetics. Plant molecular biology, 53(1), 247–259. 10.1023/B:PLAN.0000009297.37235.4a

Roxström-Lindquist, K., Terenius, O., & Faye, I. (2004). Parasite-specific immune response in adult Drosophila melanogaster: a genomic study. EMBO Rep, 5(2), 207–212. 10.1038/sj.embor.7400073

Sakamoto, A., Ueda, M., & Morikawa, H. (2002). Arabidopsis glutathione-dependent formaldehyde dehydrogenase is an *S*-nitrosoglutathione reductase. FEBS Lett, 515(1-3), 20–24. 10.1016/s0014-5793(02)02414-6

Schindelin, J., Arganda-Carreras, I., Frise, E., Kaynig, V., Longair, M., Pietzsch, T., Preibisch, S., Rueden, C., Saalfeld, S., Schmid, B., Tinevez, J. Y., White, D. J., Hartenstein, V., Eliceiri, K., Tomancak, P., & Cardona, A. (2012). Fiji: an open-source platform for biological-image analysis. Nat Methods, 9(7), 676–682. 10.1038/nmeth.2019

Schopfer, P. (2001). Hydroxyl radical-induced cell-wall loosening *In vitro* and in vivo: implications for the control of elongation growth. Plant J, 28(6), 679–688. 10.1046/j.1365-313x.2001.01187.x

Steffen-Heins, A., & Steffens, B. (2015). EPR spectroscopy and its use in planta—a promising technique to disentangle the origin of specific ROS [Mini Review]. Frontiers in Environmental Science, 3. 10.3389/fenvs.2015.00015

Su, T., Wang, P., Li, H., Zhao, Y., Lu, Y., Dai, P., Ren, T., Wang, X., Li, X., Shao, Q., Zhao, D., Zhao, Y., & Ma, C. (2018). The *Arabidopsis* catalase triple mutant reveals important roles of catalases and peroxisome-derived signaling in plant development. J Integr Plant Biol, 60(7), 591–607. 10.1111/jipb.12649

Treffon, P., Rossi, J., Gabellini, G., Trost, P., Zaffagnini, M., & Vierling, E. (2021). Quantitative Proteome Profiling of a *S*-nitrosoglutathione Reductase (GSNOR) Null Mutant Reveals a New Class of Enzymes Involved in Nitric Oxide Homeostasis in Plants [Original Research]. *Frontiers in Plant Science*, Volume 12–2021. 10.3389/fpls.2021.787435

Willekens, H., Chamnongpol, S., Davey, M., Schraudner, M., Langebartels, C., Van Montagu, M., Inzé, D., & Van Camp, W. (1997). Catalase is a sink for H2O2 and is indispensable for stress defence in C3 plants. The EMBO Journal, 16(16), 4806–4816. 10.1093/emboj/16.16.4806

Yu, M., Lamattina, L., Spoel, S. H., & Loake, G. J. (2014). Nitric oxide function in plant biology: a redox cue in deconvolution. New Phytol, 202(4), 1142–1156. 10.1111/nph.12739

Yun, B. W., Feechan, A., Yin, M., Saidi, N. B., Le Bihan, T., Yu, M., Moore, J. W., Kang, J. G., Kwon, E., Spoel, S. H., Pallas, J. A., & Loake, G. J. (2011). *S*-nitrosylation of NADPH oxidase regulates cell death in plant immunity. Nature, 478(7368), 264–268. 10.1038/nature10427

Zimmermann, P., Heinlein, C., Orendi, G., & Zentgraf, U. (2006). Senescence-specific regulation of catalases in *Arabidopsis* thaliana (L.) Heynh. Plant, Cell & Environment, 29(6), 1049–1060. 10.1111/j.1365-3040.2005.01459.x

